# Structure of an asymmetric pretriggered HIV-1 envelope glycoprotein trimer

**DOI:** 10.64898/2026.12.14.773787

**Authors:** Qihao Wang, Shijian Zhang, Zhiqing Zhang, Saumya Anang, Eden P. Go, Haitao Ding, Zhuan Qin, Walther Mothes, Heather Desaire, John C. Kappes, Joseph Sodroski, Youdong Mao

**Author notes:** These authors jointly supervised this work: Joseph Sodroski, Youdong Mao Correspondence. These authors contributed equally: Qihao Wang, Shijian Zhang. Current affiliation: McArdle Laboratory for Cancer Research, Department of Oncology, University of Wisconsin School of Medicine and Public Health, Madison, Wisconsin, USA 53705; University of Wisconsin Carbone Cancer Center, University of Wisconsin School of Medicine and Public Health, Madison, Wisconsin, USA. 53705; Institute for Molecular Virology, University of Wisconsin-Madison, Madison, Wisconsin, USA. 53706.

## Abstract

The pretriggered conformation (PTC) of the human immunodeficiency virus (HIV-1) envelope glycoprotein (Env) trimer [(gp120/gp41)_3_] undergoes CD4 receptor-induced transitions critical for virus entry. Most broadly neutralizing antibodies recognize the PTC, which resists binding of poorly neutralizing antibodies (pNAbs). We determined cryo-EM structures of PTC-stabilized membrane HIV-1 Env trimers in lipid-nanodiscs, revealing the gp41 transmembrane and membrane-proximal external regions (MPER) in atomic detail. Env tilting in the nanodisc membrane is allosterically coupled to trimer asymmetry, with one large and two small interprotomer interfaces. Each Env protomer exhibits different degrees of progression of the dynamic gp41 MPER and heptad repeat (HR1_N_) elements towards downstream entry-related helical conformations. Flexible asymmetric bonding patterns in the interprotomer interfaces regulate the distinct opening angles between the protomers. The asymmetric architecture of the HIV-1 Env PTC can facilitate CD4 binding and triggering while restricting pNAb access. Trimer asymmetry increases the diversity of interprotomer interfaces presented to the host immune system.

## Introduction

The entry of human immunodeficiency virus (HIV-1), the etiologic agent of AIDS, into host cells is mediated by the viral envelope glycoprotein (Env) trimer [(gp120/gp41)_3_]^1–3^. Binding of the gp120 subunit to the receptors, CD4 and CCR5/CXCR4, triggers a series of conformational changes that open the Env trimer and ultimately lead to the fusion of the viral and target cell membranes^1–3^. The pretriggered conformation (PTC) of HIV-1 Env is metastable, retaining the high potential energy required to negotiate transitions through receptor-bound intermediates and to refold gp41 into the membrane-fusing six-helix bundle (6HB)^2–5^. CD4 binding to the Env PTC initially induces an asymmetric default intermediate state (DIS), followed by the full CD4-bound open conformation^6–10^. Binding to the chemokine receptor, either CCR5 or CXCR4, promotes the formation of the gp41 6HB, a trimer of hairpins consisting of helical heptad repeat regions (HR1 and HR2)^4,5^. HR1 includes N- and C-terminal subregions, designated HR1_N_ and HR1_C_, respectively; upon CD4 binding, HR1_C_, HR1_N_ and the fusion peptide-proximal region (FPPR) form a long HR1 helix that projects the fusion peptide (FP) towards the target cell membrane^4,5,10^. Receptor binding also induces the gp41 α8 and α9 helices and the membrane-proximal external region (MPER) to form the long HR2 helix near the viral membrane. Receptor-induced antiparallel assembly of three HR1 and three HR2 helices into the 6HB apposes the target cell membrane (with FP) and viral membrane (with the gp41 transmembrane (TM) region)^1–5^.

The PTC is the target for most broadly neutralizing antibodies (bNAbs), which are inefficiently elicited during natural infection or by vaccination^11,12^. An exceptional group of bNAbs directed against the gp41 MPER recognizes the CD4-bound Env conformation; interactions with the viral membrane can contribute to their effectiveness^13–16^. Poorly neutralizing antibodies (pNAbs), which are elicited at high titers during natural infection, do not recognize the PTC; instead, pNAbs bind Envs that are open, uncleaved, or disassembled^11,12^.

HIV-1 Envs exhibit strain-dependent differences in triggerability, which is defined as the propensity to make transitions from the metastable PTC to more stable downstream conformations^17^. Env triggerability is inversely related to the stability of the PTC^18,19^. Envs from different HIV-1 strains, depending on PTC stability, spontaneously sample conformations other than the PTC, even in the absence of CD4^20^. Such spontaneous opening of Env may promote binding to CD4 on receptor-poor target cells but can also increase HIV-1 susceptibility to neutralization by the abundant pNAbs elicited during natural infection. CD4 and most bNAbs bind the Env PTC using a narrow range of approach angles; Env quaternary structure and heavy glycosylation restrict the access of pNAbs that utilize approach angles beyond this range^11,12,21^.

Current structural information on HIV-1 Env trimers is inadequate to understand fully the nature of the PTC and the mechanisms by which it is maintained^22^. Proteolytic cleavage reduces Env conformational flexibility and contributes to the stability of the membrane Env PTC^23,24^. Env cleavage, along with a helix-breaking HR1_N_ insertion, an artificial gp120-gp41 disulfide bond and deletion of the gp41 MPER, TM and cytoplasmic tail, has allowed the formation of native-like soluble gp140 SOSIP.664 trimers^25^. Cryo-EM and x-ray studies have resolved the structures and quaternary organization of soluble cleaved Env trimers^26,27^. Subsequent analyses defined their antigenic properties and similarities to or differences from native trimers^22,28^. However, gp41 MPER and HR1_N_, two elements that influence PTC stability, are missing or disordered, respectively, in SOSIP.664 trimers^25^. Studies of MPER-TM peptides in liposomes or solubilized Envs complexed with MPER-directed bNAbs have provided structural models of the MPER in states other than the PTC^29–33^. Understanding native Env structure and function would benefit from studies of Env in membrane-like environments under conditions in which the PTC is preserved.

Cryo-electron microscopy (cryo-EM) studies of solubilized membrane HIV-1 Env trimers have begun to address the above gaps in understanding^34–36^. These studies have benefitted from the identification of naturally occurring Env changes that additively stabilize the functional PTC^19^, the development of amphipathic copolymers for direct detergent-free solubilization of Env in lipid-membrane nanodiscs^37,38^, and the inclusion of the PTC-stabilizing HIV-1 entry inhibitor, BMS-806^6,22,39^. Uncleaved and cleaved Env trimers, some with moderately PTC-stabilizing changes, adopted reproducible asymmetric conformations in lipid nanodiscs (Figure S1A)^34–36^. These Env trimers have two large (>120°) opening angles between Protomers 1 and 2 and between Protomers 2 and 3. The gp41 HR1_N_ regions in these large interprotomer interfaces consist of long (16-20-residue) α-helices. By contrast, the HR1_N_ regions associated with the smaller (<120°) opening angle are partially ordered coils. The consistency with which this asymmetric Env trimer conformation was observed for a variety of membrane Envs purified under different conditions led to the suggestion that it represents the default intermediate state (DIS)^35,36^. The two large interprotomer interfaces of the DIS trimer may facilitate the engagement of two CD4 molecules, which are sufficient for Env triggering during virus entry^40^.

Progressive stabilization of the PTC in membrane HIV-1 Envs has improved the structural order of the membrane-proximal Env elements in cryo-EM preparations. In the moderately PTC-stabilized Tri FPPR Env trimer in A18-lipid nanodiscs, one complete MPER chain and the N-terminal part of a second MPER chain were visualized at 6-8-Å resolution^36^. The Tri FPPR Env structures suggested that three gp41 MPER chains and adjacent α9 helices, along with the gp120 C-termini, potentially form a membrane-proximal base that helps to maintain the PTC.

Here, we report cryo-EM structures of a highly PTC-stabilized TFAR Env complexed with the PTC-stabilizing entry inhibitor, BMS-806, in sulfo-cubipol-lipid nanodiscs. TFAR Env trimers are asymmetric, with only one interprotomer opening angle > 120° (Figure S1A). Antibody docking studies indicate that both large and small interprotomer interfaces of TFAR Envs effectively restrict access of pNAbs and permit binding of bNAbs, consistent with a PTC. Multiple classes of TFAR Env trimers provided 11 new examples of interprotomer interfaces ≤ 120°, presenting an unprecedented opportunity to visualize early conformations of the dynamic gp41 HR1_N_. One TFAR Env class exhibits well-resolved MPER and transmembrane (TM)-nanodisc density, revealing how Env tilting in the membrane is accommodated by asymmetry throughout Env. Significant improvements in the resolution and completeness of HR1_N_ and MPER structures shed light on the flexible bonding patterns that maintain the quaternary structure of the Env PTC. Asymmetry among the HR1_N_ and MPER constituents of each protomer facilitates progression to the respective HR1 and HR2 downstream conformations. An asymmetric PTC confers advantages to HIV-1 with respect to virus entry and the evasion of neutralizing antibodies and is an important consideration in the design of interventions.

## Results

### Purification and characterization of the cleaved full-length TFAR Env

The TFAR Env is a derivative of the wild-type HIV-1_AD8_ Env bearing the PTC-stabilizing K59A gp120 change and K574R gp41 change in addition to the six PTC-stabilizing alterations in the Tri FPPR Env (Figure S1B)^19^. These two changes significantly increased the resistance of viruses with TFAR Envs to CD4-mimetic compounds and cold inactivation, phenotypes correlated with PTC stability^19,46–49^ (Figure S1C). Membranes prepared from A549 cells expressing the full-length TFAR Env were used for Env purification. The TFAR Env was extracted directly from membranes into sulfo-cubipol-lipid nanodiscs, purified using the C-terminal six-histidine affinity tag, and counterselected with the 19b and F240 pNAbs. More than 95% of the purified TFAR Env was cleaved (Figure S1D). The purified, cleaved TFAR Env was recognized by a panel of bNAbs and not by a panel of pNAbs, similar to the recognition of cell-surface TFAR Env (Figure S1E). The TFAR Env glycosylation profile was similar to that of previously studied virion Envs (Figure S1F)^41^.

### Multiple conformers of asymmetric TFAR Env structures determined by cryo-EM

We used single-particle cryo-EM to analyze the structure of the TFAR Env in sulfo-cubipol-lipid nanodiscs. BMS-806, which decreases Env transitions from the PTC^6,22,39^, was added to the purified Env-nanodiscs after pNAb counterselection and before preparation of the cryo-grids. Extensive 2D and 3D classification without imposing symmetry constraints yielded five 3D maps that encompassed Env ectodomain residues 31–657 as well as the peptide-proximal glycans (Figure S2 and Table S1). Notably, one “MPER-rich” 3D map exhibited strong density corresponding to the gp41 MPER and transmembrane (TM) regions (Figure 1A). The map quality in the heterogeneous HR1_N_ regions and MPER/TM (in the MPER-rich class) was enhanced by the application of spIsoNet (to mitigate preferred-orientation anisotropy and particle misalignment)^42^ and CryoSieve (to enrich a compact, high-quality particle subset)^43^. The spIsoNet-assisted refinement combined with locally applied CryoSieve yielded five reconstructions (MPER-rich, t1k1, t2k5, t2k7 and t3) at global resolutions of 3.07, 3.65, 3.09, 3.08 and 3.14 Å, respectively. Remarkably, in the MPER-rich class, the MPER attained a local resolution comparable to, and in places exceeding, that of the rest of the ectodomain (Figures S3 and S4).

**Figure 1.**
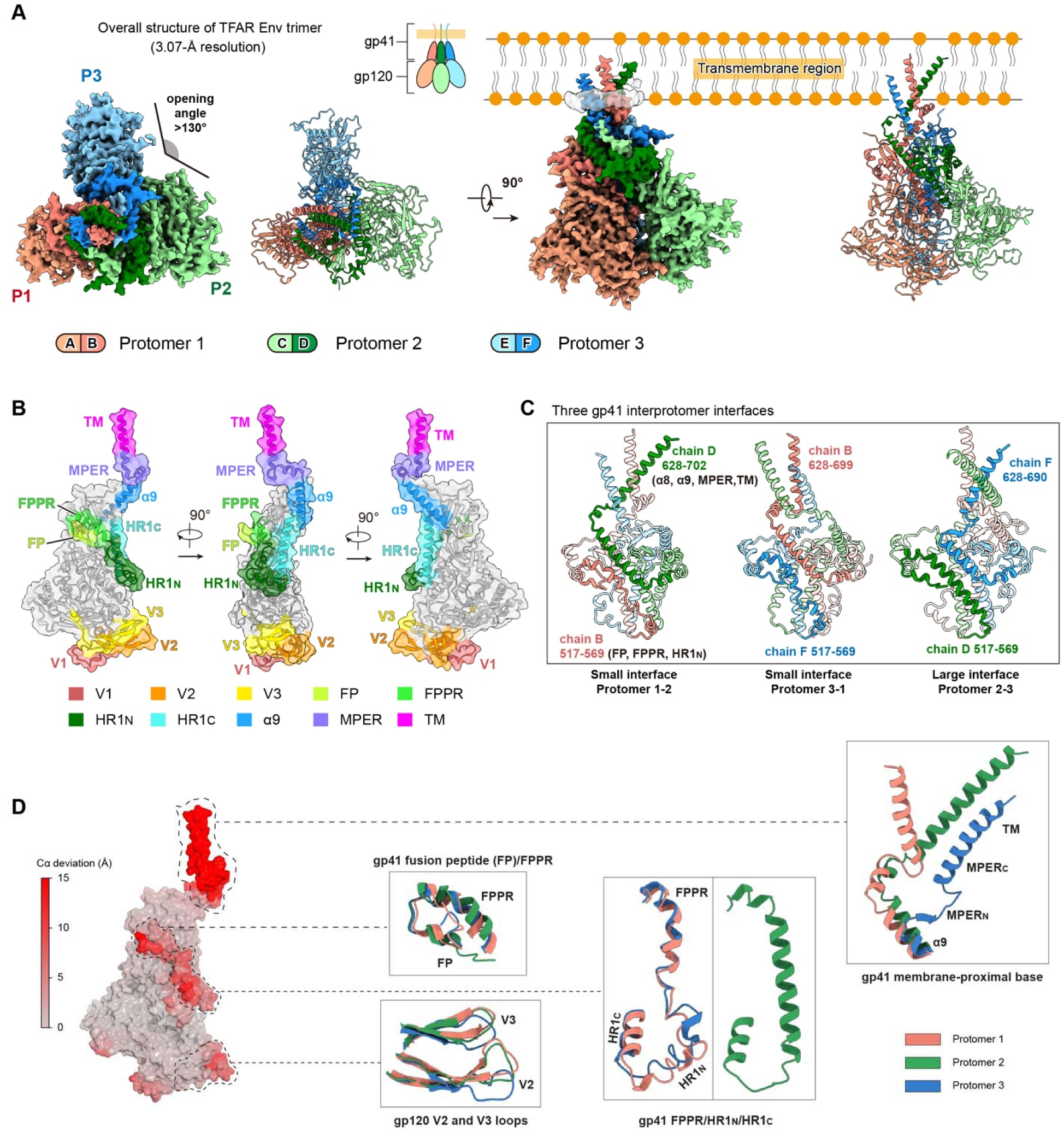
A tilted, asymmetric and MPER-rich TFAR Env reconstruction. **(A)** Cryo-EM map at an overall resolution of 3.07 Å and corresponding atomic model of the MPER-rich TFAR Env, including the complete ectodomain and most of the TM region, are shown. Lowpass-filtered density for the sulfo-cubipol–lipid nanodisc is also shown in transparent grey. Protomer 1 (P1, chains A and B), Protomer 2 (P2, chains C and D) and Protomer 3 (P3, chains E and F) are colored salmon, green and blue, respectively; chains A, C and E correspond to gp120 (lighter shades), and chains B, D and F correspond to gp41 (darker shades). The large P2-P3 interprotomer interface with an opening angle > 130° is indicated. **(B)** The Protomer 1 map and model are shown from three perspectives, with key structural elements colored. **(C)** Three gp41 interprotomer interfaces of the MPER-rich TFAR Env are shown, with chains colored as in (A). The three perspectives highlight cross-protomer interactions associated with distinct conformations of FP, FPPR and HR1_N_ in one protomer and α9, MPER and TM in the adjacent protomer. The large interface between Protomers 2 and 3 contains a long HR1_N_ helix, whereas the smaller interfaces contain partially ordered HR1_N_ regions. **(D)** Comparison of protomer-specific conformational variation. After alignment on the gp120 core, the larger of the Protomer 2-to-Protomer 1 and Protomer 3-to-Protomer 1 Cα displacements at each matched residue was mapped onto Protomer 1 (scale, 0–15 Å). Protomer 1 is shown from the same perspective as in the left panel of (B). Insets show local conformational differences among the protomers, including those in the fusion peptide (FP), V2 and V3 loops, FPPR–HR1_N_-HR1_C_ region and MPER–TM base. Ribbon diagrams are colored according to the Env protomer, as in (A).

The TFAR trimers share an overall topology with each other and with those of soluble and membrane Env trimers^26–28,32–36^. In all these structures, the gp120 subunits project from the gp41 subunits, with the gp41 HR1_C_ regions forming a three-helix bundle. The TFAR Env trimers all lack C3 symmetry due in part to differential rotation of the protomers with respect to the trimer axis (Figures 1A and S1A). The adjacent TFAR Env protomers exhibit the following geometric relationship: one opening angle (between Protomers 2 and 3) is > 120° and the other two opening angles are less than or approximately equal to 120°. This asymmetry differs from that of the previously studied AD8, AE2 and Tri FPPR membrane Env trimers, where two opening angles are > 120° ^34–36^. The observed asymmetric conformations of the AD8, AE2 and Tri FPPR Env trimers could be derived from the TFAR Env trimers by a counterclockwise rotation of Protomer 2 (viewed from the perspective of the viral membrane) (Figure S1A). The Protomer 2-Protomer 3 interfaces of the TFAR Envs exhibited larger opening angles than those of the AE2 and Tri FPPR Envs (Figure S5A). The MPER-rich and t2k5 TFAR Envs had the largest opening angles (∼139° for gp41 and ∼131° for gp120). We note that the asymmetry of the TFAR Env trimers is not explained by non-uniform occupancy of BMS-806 (Figure S4C).

We examined the relationship between the opening angles of the gp120 and gp41 subunits in the TFAR/Tri FPPR/AE2 Envs (Figure S5A). In the small interprotomer interfaces, the gp41 subunits exhibited smaller opening angles than the gp120 subunits; in the large interprotomer interfaces, the gp41 opening angles exceeded those of gp120. A similar relationship between the gp120 and gp41 opening angles was seen in solubilized Env trimers bound by two Fabs of the PGT151 bNAb^27,32^ (PDB 5FUU and 6OLP) (Figure S5A); the PGT151 Fabs bind two smaller interprotomer interfaces, leaving the large interface free of antibody. The consistency of these observations suggests that the interprotomer opening angles are determined by coordinated adjustments in gp120 and gp41 conformation rather than simple rigid-body rotations of the protomers.

### Structures of the TFAR Envs

The protein folds and glycan structures of the gp120 subunits in the different classes of TFAR Envs were similar to each other and to those of previously reported HIV-1 Env trimer structures^26–28,32–36^ (Figure 1A). When the gp120 subunits were aligned, conformational differences among the TFAR classes and the individual protomers within a class were observed in the gp120 V2 and V3 variable loops and in the gp41 fusion peptide (FP), FPPR, HR1_N_, α9, MPER and TM regions (Figures 1B–1D).

The conformations of the gp41 FP, FPPR and HR1_N_ regions in the TFAR Envs are strongly correlated with the opening angles of the interprotomer interfaces (Figure S5B), a relationship that was observed for other Env trimers solubilized from membranes^34–36^. In the large TFAR interprotomer interfaces (between Protomers 2 and 3), the chain D gp41 FP is buried and the HR1_N_ region is helical, extending the FPPR α-helix. By contrast, in the small interprotomer interfaces, FP is exposed and the HR1_N_ regions are partially ordered coils with low helicity (Figures 1C, 1D).

### Membrane-proximal TFAR Env structures

In the MPER-rich TFAR class, all three MPER chains can be traced, along with substantial portions of the TM helices. The MPER chains of the Env protomers interlock to form the membrane-proximal base of the trimer (Figures 1C and 2). In each face of the membrane-proximal base, a gp120 C-terminal segment is sandwiched between the MPER_N_ segment of the adjacent protomer and the α9 helix of the cognate gp41 subunit (Figure 2D). Conformational differences in the α9 helices, MPERs and TM regions among the three gp41 protomers (chains B, D and F) were evident (Figures 2A, 2B).

**Figure 2.**
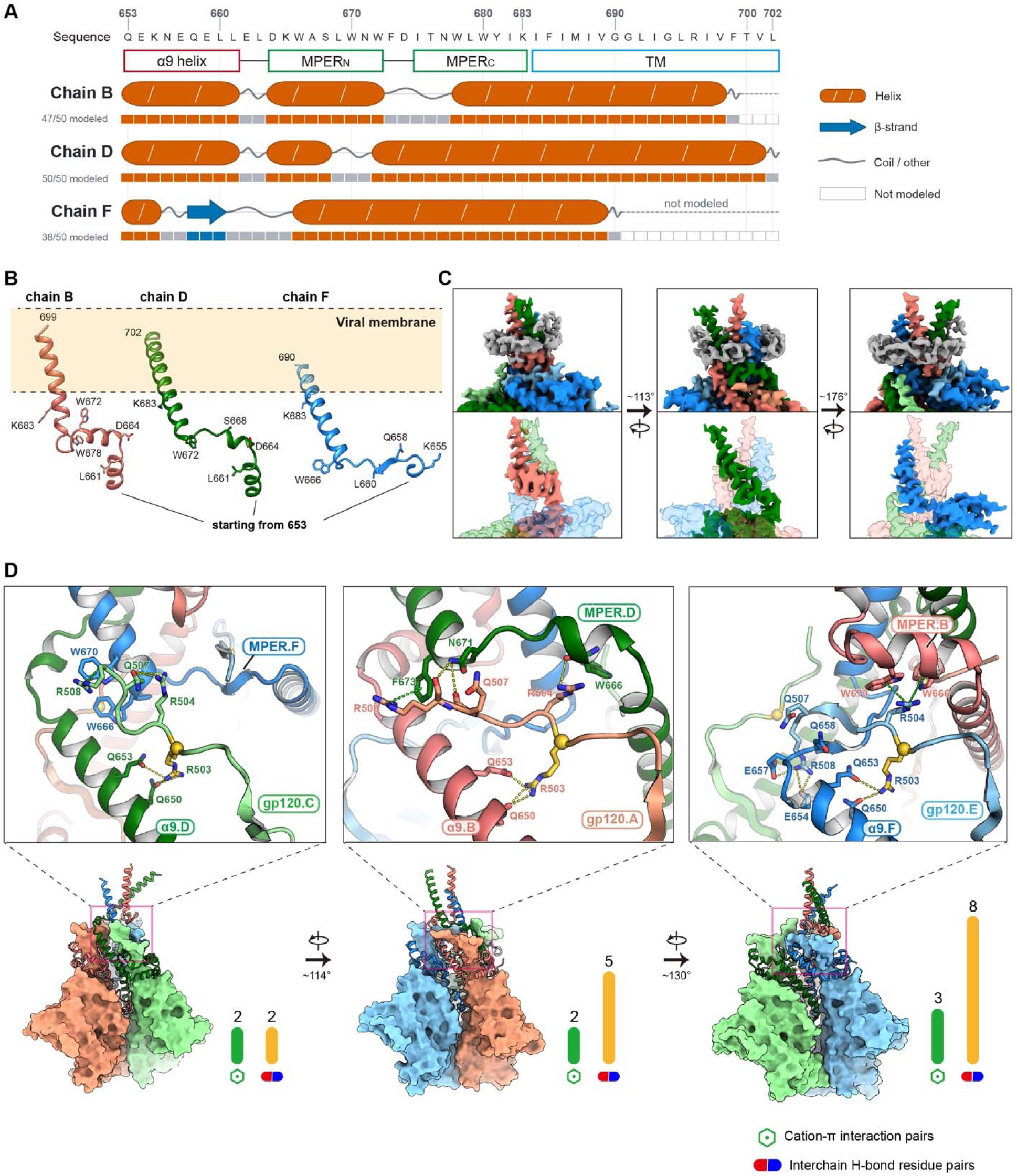
Protomer-specific architecture and interchain bonding in the membrane-proximal base of the MPER-rich TFAR Env. **(A)** Secondary structures and modeled coverage of gp41 residues 653–702 in chains B, D and F of the MPER-rich TFAR Env reconstruction. The α9, MPER_N_, MPER_C_ and TM segments are indicated above the sequence; helices, β-strand, coil and unmodeled residues are shown as indicated in the key. **(B–D)** The chains of the MPER-rich TFAR Env are colored as in the legend to Figure 1A. **(B)** Conformations of the chains corresponding to those in (A) are positioned relative to the boundary of the viral membrane (between Lys 683 and Ile 684). Labeled residues mark secondary-structure boundaries. At their carboxyl termini, chains B, D and F were modeled to residues 699, 702 and 690, respectively. **(C)** Successive rotations show the raw density for the well-resolved MPER and proximal TM helices. The upper row includes the surrounding nanodisc density (grey); the lower row highlights one protomer in each subpanel. **(D)** Three views of the asymmetric membrane-proximal base and close-ups of its three interprotomer interfaces. In the lower row, gp120 and gp41 are shown as surface and cartoon representations, respectively. In each interface, the gp120 carboxyl terminus is interposed between its cognate gp41 α9 helix and the MPER of a neighboring protomer. Candidate cation-π and interchain hydrogen-bond pairs are labeled; the bonds are represented as broken lines colored according to the key; the numbers in the keys indicate the sum of the interactions identified in each of the three interprotomer interfaces. Increasing compactness from left to right accompanies the protomer-specific MPER conformations. Residues and chain-specific α9, MPER and gp120 C-terminal elements are labeled in the close-ups.

At a low contour level, moderately ordered density at the boundary of the nanodisc is evident that may correspond to the sulfo-cubipol copolymer (Figures 3A, 3B). This boundary coincides with the positions of Lys 683, the C-terminal MPER_C_ residue, on the MPER-rich TFAR protomers (Figure 2B). Comparing planes passing through the Lys 683 residues and Val 580 in HR1_C_ indicates that the MPER-rich TFAR Env is tilted 18.7° with respect to the nanodisc membrane (Figure 3A). This is within the range observed for unliganded Env trimers in the viral membrane, which tilt up to 30° with median values at 17.8°^44,45^ .

**Figure 3.**
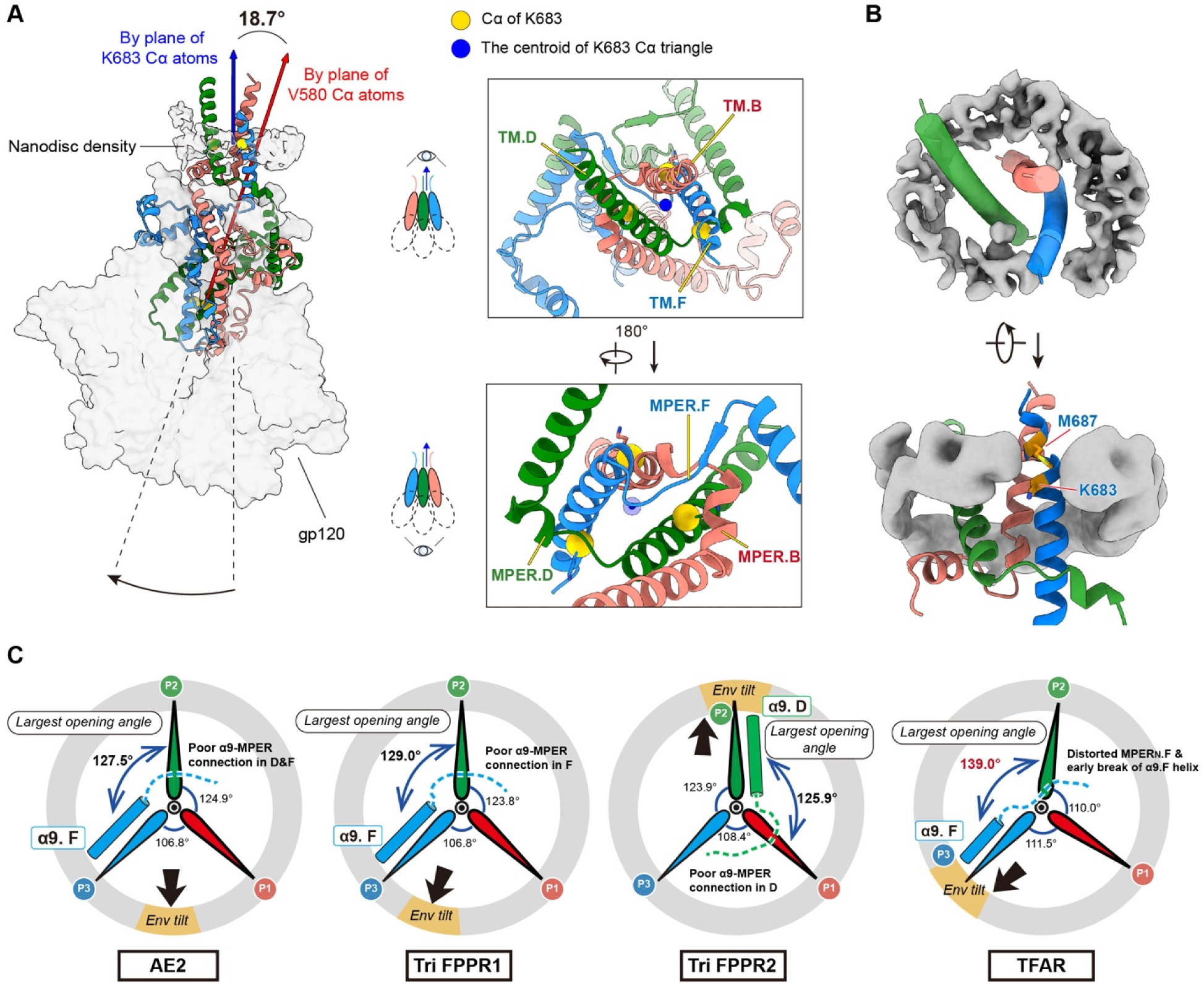
Coupling of Env tilt in the membrane and asymmetry in the Env ectodomain. (A–C) The chains and schematic diagrams of the MPER-rich TFAR Env are colored as in the Figure 1A legend. **(A)** The TFAR Env tilt in the nanodisc membrane was measured. The angle between the normals to the Cα planes formed by the three Lys 683 residues (at the MPER-TM junction) and the three Val 580 residues (in HR1_C_) is 18.7°. Yellow spheres mark Lys 683 Cα atoms, and the blue sphere marks the centroid of the Lys 683 Cα triangle. Insets show views of the membrane-proximal base from the perspectives of the viral membrane (upper panel) and target cell (lower panel). MPER.F lies closest to the centroid, whereas TM.B is the least tilted. **(B)** The upper panel shows a membrane-normal view of the raw nanodisc density (in grey) surrounding the asymmetric TM bundle, from a perspective similar to that of the upper panel of (A). The lower panel shows a side view of the lowpass-filtered nanodisc density in grey. Lys 683 and Met 687 of chain F face a notch in the nanodisc density, coinciding with reduced local map density that limits modeling of this TM segment. **(C)** Schematics relating Env tilt, α9–MPER connectivity and the largest interprotomer opening angle in the AE2, Tri FPPR1, Tri FPPR2 and TFAR Env trimers^34–36^. Arrows indicate the observed tilt direction; opening angles and the α9 chain associated with reduced MPER connectivity are labeled.

The TFAR MPER-rich Env tilts in the lipid-nanodisc towards Protomer 3. This tilting is associated with asymmetry throughout the Env trimer, including the MPER and TM regions. The tilting of the MPER-rich TFAR Env towards Protomer 3 is expected to place particularly high stress on the membrane-proximal base opposite the tilt direction. Consequently, the effects of Env tilting should be more apparent in the following order: chain F > chain D > chain B. Indeed, compared with the corresponding gp41 elements in the MPER-rich TFAR Env chain B, the chain D and F TM helices splay away from the trimer axis and the MPER_C_ helices extend in the N-terminal direction; the MPER_N_ helices are shorter (in chain D) or completely absent and replaced by a short β-strand (in chain F) (Figures 2A, 2B and 3A).

The PTC-stabilized TFAR/Tri FPPR/AE2 Env structures support a general relationship between the direction of Env tilt and the large opening angle of the clockwise adjacent interprotomer interface (viewed from the perspective of the viral membrane) (Figure 3C). Increased flexibility between the α9 helix in the Env protomer towards which the tilt occurs and the cognate MPER_N_ region (which is situated opposite the tilt direction) can disrupt interactions between the involved α9 helix and the associated FPPR-HR1_N_ region on the clockwise adjacent protomer (see below). This allosteric coupling between α9-MPER-TM regions on one protomer and FPPR-HR1_N_ regions on the adjacent protomer links Env tilting and interprotomer opening angles.

Because of the differences in conformations of the MPER and α9 helices among the MPER-rich TFAR Env protomers, the specific bonding patterns in each of the faces of the membrane-proximal base differ (Figure 2D). The number of interchain bonds is less for the MPER.F/gp120.C/α9.D interface, likely because of the less structured MPER_N_.F segment (656-666). All three interprotomer interfaces have examples of cation-π bonds involving Trp residues in the MPER and Arg residues in the gp120 C-terminus, as well as hydrogen bonds such as those between Gln 650/Gln 653 in α9 and Arg 503 in the gp120 C-terminus. Changes in these MPER amino acid residues result in viruses with phenotypes suggestive of PTC destabilization (Table S2)^46^.

### The gp41 FPPR region

The gp41 FPPR region is highly conserved among HIV-1 strains and has been implicated in the regulation of Env triggerability^19,47–49^. The FPPR conformations in the small and large TFAR Env interprotomer interfaces differ and are strongly influenced by interactions with the α9 helix on the counterclockwise adjacent protomer (viewed from the perspective of the viral membrane). For example, in one of the small MPER-rich TFAR interprotomer interfaces, Gln 652 in α9.D forms a 3.4-Å bond with Met 535.B, changes in which can influence PTC stability^19,49^ (Figures 4A, 4B). By contrast, in the large interprotomer interface, these residues are nearly 20 Å apart, reflecting a major shift in the position of the FPPR 530-535 helix away from the α9 helix on the neighboring protomer. Other FPPR residues such as Arg 542 contact different α9 residues in the small and large TFAR Env interfaces, impacting the conformation of both the FPPR and its cognate HR1_N_. The toggling of the FPPR conformation by α9 provides a mechanism by which tilt-related changes in the membrane-proximal base can influence HR1_N_ conformation and interprotomer opening angles.

**Figure 4.**
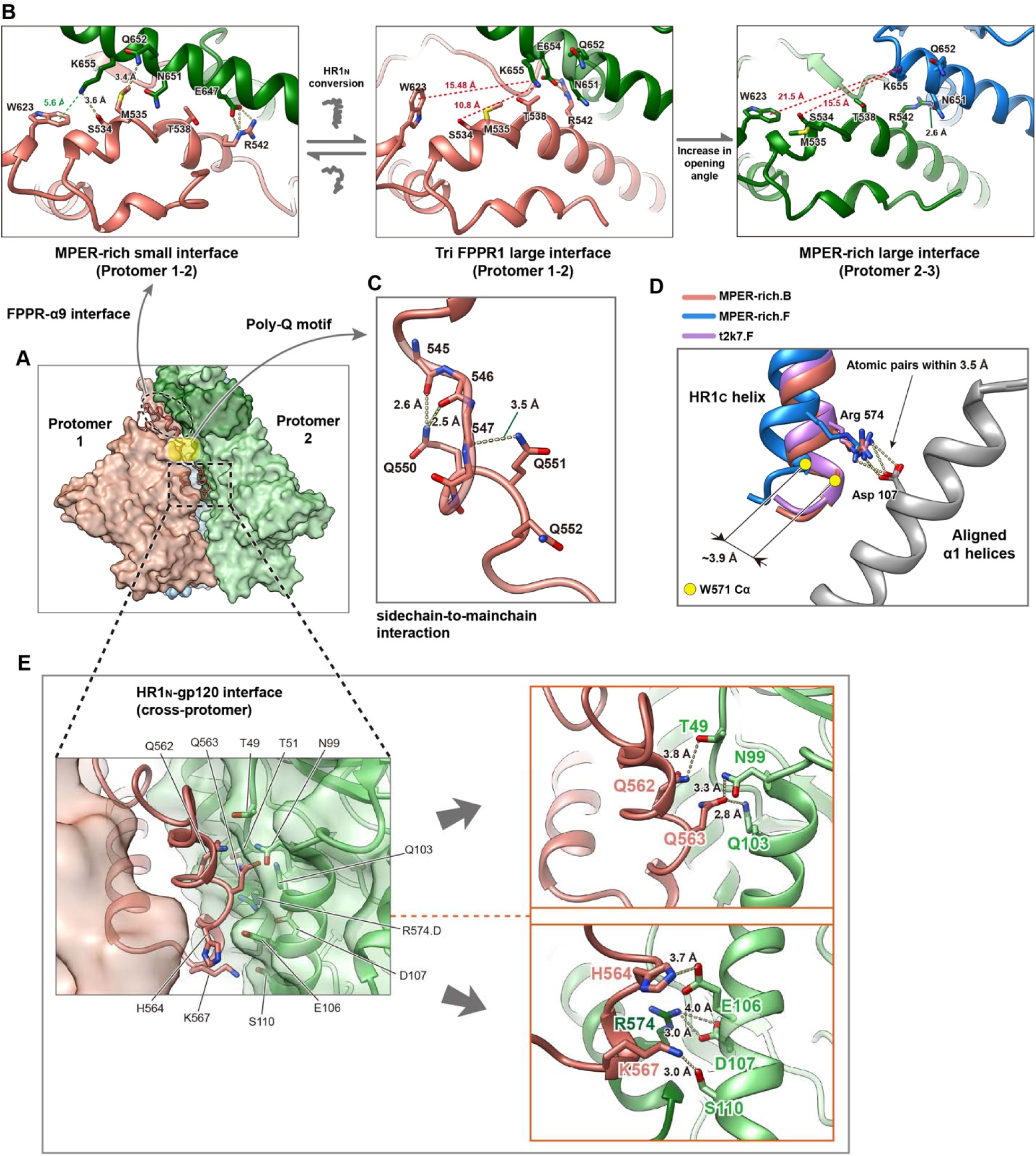
**Stabilization of distinct interprotomer conformations by flexible FPPR–**α**9 and HR1_N_ bonding networks. (A,B,C,E)** The MPER-rich TFAR Env map and model are colored as in the Figure 1A legend (P1 salmon, P2 green and P3 blue). **(A)** A side view is shown of the MPER-rich TFAR Env map, with the model of gp41 Chain B. The viral membrane is at the top of the image. The broken oval and box indicate Env regions enlarged in the accompanying closeups. **(B)** Representative FPPR–α9 interfaces in the MPER-rich TFAR and Tri FPPR1 Env conformers. The small interprotomer interface between Protomers 1 and 2 of the MPER-rich TFAR Env (left) is stabilized by multiple bonds between α9.D and FPPR.B; for example, the PTC-stabilizing Met 535.B^19,49^ is positioned 3.4 Å from Gln 652.D. The middle and right panels show examples of interprotomer interfaces with progressively larger opening angles; the labeled distances illustrate progressive separation and reorganization of FPPR and α9 residues as the interface enlarges and HR1_N_ becomes more helical. **(C)** Examples of short sidechain-to-mainchain contacts involving Gln 550.B and Gln 551.B, which are located within the glutamine-rich locus a of HR1_N_. Contact distances are shown. **(D)** Superposition of the TFAR MPER-rich.B, MPER-rich.F and t2k7.F HR1_C_ helices and corresponding gp120 α1 helices after alignment on α1 residues 100–114. Yellow spheres mark the Trp 571 Cα positions, which are separated by approximately 3.9 Å because of the deviation of the HR1_C_ N-terminus in the MPER-rich.F chain (Protomer 3). Candidate Arg 574–Asp 107 atomic pairs within 3.5 Å are shown. **(E)** Representative contacts are shown between HR1_N_.B of Protomer 1 and an adjacent gp120.C subunit in Protomer 2. The left view shows the HR1_N_ segment between the surrounding surfaces in the interprotomer interface. At right, the upper close-up shows Gln 562/Gln 563 contacts with Thr 49, Asn 99 and Gln 103; the lower close-up shows a network including the PTC-stabilizing residues His 564, Lys 567 and the TFAR-specific Arg 574^19,48,49^ interacting with Glu 106, Asp 107 and Ser 110 on the gp120.C α1 helix. Distances are indicated in Å. The abundance of hydrogen-bond donors and acceptors may permit interchangeable residue contacts in this region and accommodate diverse HR1_N_ conformations.

### Conformations of the gp41 HR1_N_ region

The gp41 HR1_N_ region is situated in the interprotomer interface and thus is well positioned to regulate PTC stability and gp120-gp41 association^19,47–49^. The structure of the dynamic HR1_N_ region prior to its transformation into a long α-helix is currently undefined. As the Env interprotomer opening angle is strongly correlated with HR1_N_ helicity (Figure S5B), non-helical HR1_N_ conformations critical for maintenance of the PTC are expected to reside in the small interprotomer interfaces. TFAR Env provided 11 new HR1_N_ structures associated with interprotomer opening angles ≤ 120°. We compared these with the structures of the AE2, Tri FPPR1 and Tri FPPR2 HR1_N_.F regions from the small Protomer 3-Protomer 1 (P3-P1) interface, which were previously solved at a lower resolution^35,36^. We also analyzed a C3-symmetric HIV-1 Env trimer predicted by AlphaFold 3^50^.

We used EnsembleFlex^51^ to evaluate the gp41 subunits (residues 520-655) of the TFAR/Tri FPPR/AE2 classes. In this gp41 segment, HR1_N_ is a major contributor to conformational heterogeneity (Figure S3G). EnsembleFlex uses multiple criteria to group the gp41 conformations into related clusters (Figure S6). As expected, the long HR1_N_.D helices in the larger (P2-P3) interprotomer interfaces clustered separately from the HR1_N_.B and HR1_N_.F structures associated with the smaller P1-P2 and P3-P1 interprotomer interfaces, respectively (Figure S7A). The latter TFAR HR1_N_ regions were grouped into four clusters and the Tri FPPR1, Tri FPPR2 and AE2 HR1_N_.F regions into a fifth cluster (Figure S7A). Three of the TFAR HR1_N_ clusters (Clusters 1, 3 and 4) and the AE2/Tri FPPR 1/2 cluster (Cluster 2) were equidistantly related. Another TFAR cluster (Cluster 5) was situated more distantly from the main cluster, as were the HR1_N_ regions of a solubilized membrane SOSIP Env trimer (7SC5)^78^, PGT151 antibody-bound Envs (5FUU and 6OLP)^27,32^ and an AlphaFold 3-predicted Env trimer (AF3)^50^.

The HR1_N_ regions of the TFAR and Tri FPPR1/2 Envs exhibited various degrees of helicity (Figure 5). When present, the α-helices or 3LJLJ helices were situated in two loci, locus a (^548^IVQQQ^552^) or locus b (^558^AIEAQQHLL^5^^66^). Although the EnsembleFlex clustering criteria extend beyond secondary structure, the Cluster 1 HR1_N_ regions generally formed helices at locus b, whereas the HR1_N_ regions of Clusters 2 and 5 exhibited helices at locus a. In Clusters 3 and 4, a short helical structure (locus i) is situated in the HR1_N_ region between these loci. Even when formal α-helices or 3LJLJ helices are not present at locus a or b, nascent helical structures are apparent in the aligned HR1_N_ regions (Figure 5). As discussed below, the robust H-bonding capacity of the conserved glutamine residues in loci a and b favors the formation of helix-stabilizing intrachain bonds. These observations are consistent with a model of the Env PTC in which the HR1_N_ regions in the small interprotomer interfaces are of low helicity but are poised to undergo transitions to more helical structures, starting in locus a and/or locus b.

**Figure 5.**
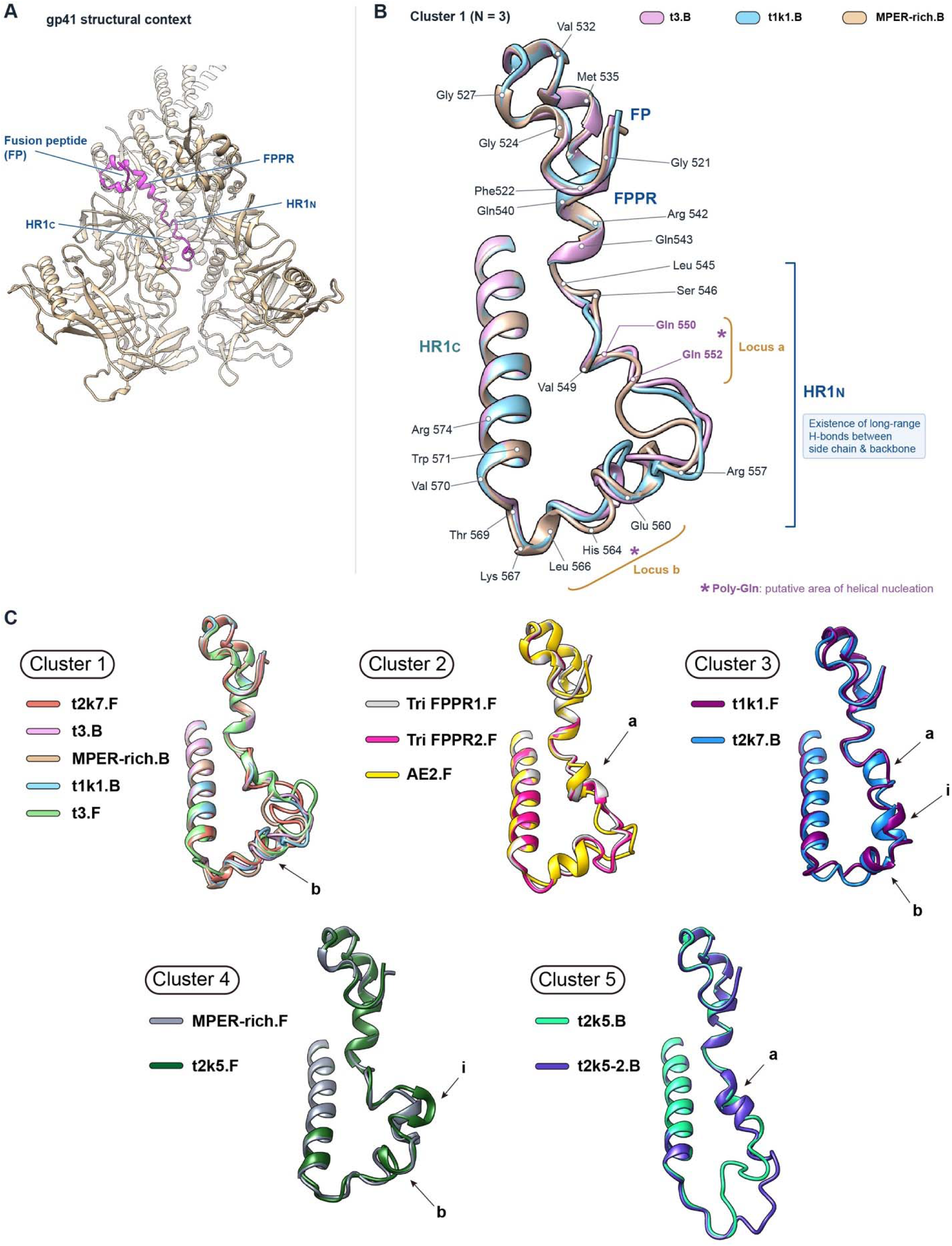
Distinct loci of helical nucleation within the gp41 HR1_N_ conformers in the small interprotomer interfaces. **(A)** The gp41 fusion peptide (FP), FPPR, HR1_N_ and HR1_C_ regions within the small P1-P2 interprotomer interface of the MPER-rich TFAR Env trimer are shown. **(B)** Superposition of three TFAR Cluster 1 conformers (t3.B, t1k1.B and MPER-rich.B), showing the FP, FPPR, HR1_N_ and HR1_C_ elements with selected residues labeled. Loci a and b are candidate sites of helical nucleation and contain glutamine-rich tracts (indicated with asterisks); long-range sidechain-to-backbone hydrogen bonds may support the nucleation process. **(C)** Superpositions of the indicated gp41 conformers in Clusters 1–5, oriented as in (B). Arrows labeled a and b mark helices or nascent helical turns at loci a and b, respectively; i marks a short intervening helix observed in selected conformers. Structures are colored by model and chain, as shown in the keys.

To test this model, we examined the relationship between the opening angles and HR1_N_ structures in the TFAR/Tri FPPR/AE2 Env interprotomer interfaces. We found that the opening angle of the large gp41 P2-P3 interprotomer interface is inversely related to the absolute value of the difference between the other two gp41 opening angles (Figures S5C and S7B). In the Env trimers with the largest P2-P3 interfaces (e.g., TFAR MPER-rich, t3 and t2k5), the P3-P1 and P1-P2 interfaces are more balanced, their opening angles differing by less than 3°. As the opening angle of the large P2-P3 interface decreases, the other two interfaces exhibit more dissimilar opening angles. The helicity of the HR1_N_ regions in the small interprotomer interfaces increases in relation to the interprotomer opening angle (Figure S5D). HR1_N_ conformers of low helicity exhibit helices at either locus a or locus b.

### Patterns of HR1N bonding

A corollary of the above model is that the conformation of the HR1_N_ region in the metastable PTC depends upon its bonding to surrounding structures (cognate gp120, adjacent gp120 and adjacent gp41) as well as upon intrachain bonds. How does the gp41 HR1_N_ region, which varies in conformation in the different Env protomers, maintain this bonding? In most cases, the resolution of the HR1_N_ region in the TFAR and Tri FPPR Env classes was sufficient to determine the amino acid register, to assign sidechain orientations and to evaluate bonding patterns (Figure S8). The bonding profiles of HR1_N_ residues 545-571 in the small interprotomer interfaces differed among and often within the clusters, as expected from their unique conformations. Notably, in the different HR1_N_ conformers, the same amino acid residue in HR1_N_ often contacts distinct target residues on surrounding Env structures (Figures S9 and S10A).

Conversely, certain gp120 and gp41 residues in the Env structures surrounding HR1_N_ form bonds with multiple HR1_N_ residues in the smaller interprotomer interfaces of the TFAR, Tri FPPR and AE2 Envs (Figure S10A, upper panel). Seventy-five percent of these bonding partners are hydrogen bond donors and/or acceptors, explaining their desirability as targets. The metastability of the different HR1_N_ conformers observed in the small interprotomer interfaces of the TFAR/Tri FPPR Envs apparently benefits from the interchangeability of a subset of binding partners. By contrast, the gp41 HR1_N_ regions from the large interprotomer interfaces of the TFAR/Tri FPPR Envs demonstrated a much narrower range of contacts with surrounding structures (Figure S10A, lower panel).

The TFAR/Tri FPPR Env structures suggest that in addition to the intersubunit bonds discussed above, intrachain bonds also maintain the observed HR1_N_ conformations. The side chains of HR1_N_ residues in two glutamine-rich tracts, ^550^QQQNN^554^ and ^562^QQ ^563^, are well positioned to form hydrogen bonds with the mainchain oxygen and nitrogen atoms of the *n-3* and *n-4* residues. These glutamine-rich tracts are in locus a and locus b, respectively, frequent sites of helix formation in HR1_N_ conformers (Figure 5). Polyglutamine sequences can form helices stabilized by unconventional hydrogen bonds between the glutamine side chains and backbone carbonyls that supplant the canonical backbone hydrogen bonds typically found in helices; in the androgen-receptor peptide, N-terminal Leu residues enhance these interactions^52^. Likewise, the frequent participation of the Gln 550 NE2 nitrogen in hydrogen bonds with the mainchain carbonyl oxygens of the *n-5* to *n-3* residues (^545^LSG^547^) in different TFAR/Tri FPPR Envs may be facilitated by the two hydrophobic residues (Ile 548 and Val 549) preceding the glutamine-rich tract (Figure 4C). Of note, even in TFAR Envs that lack a formal helix at locus a, the interaction of the Gln 550 side chain with *n-3* or *n-4* mainchain oxygen atoms stabilizes a right-hand turn suggestive of a nascent helix. Gln 562 in locus b participates in similar short-range (*n-3*) bonding but also is involved with long-range interactions that bridge loci a and b. These intrachain bonds, which involve highly conserved HR1_N_ elements^80^, may stabilize HR1_N_ substates and facilitate orderly transitions from the PTC to more helical structures.

### Commonality of HR1_N_ bonding

We hypothesized that the HR1_N_ structures observed in the small interprotomer interfaces of the TFAR/Tri FPPR/AE2 Envs represent substates related to a small number of predominant conformations. In this case, HR1_N_ structures closer to the predominant conformation(s) should share more features. Taking advantage of the availability of bonding information for multiple HR1_N_ conformers, we quantified the degree to which the interchain bonding contacts of each model exhibited commonality with the bonding of the ensemble of models. The HR1_N_ structures of the Cluster 1 t1k1.B and MPER-rich.B TFAR Envs ranked first and second, respectively, in this analysis (Figure S10B). These were followed in rank by the Cluster 2 Tri FPPR2.F and Tri FPPR1.F structures and two additional Cluster 1 HR1_N_ structures, t2k7.F and t3.B. The backbone traces of these top-ranking HR1_N_ structures bear an overall similarity, differing in the formation of a helix at locus b for the Cluster 1 Envs and at locus a for the Cluster 2 Envs (Figure 5C). Apparently, within the diverse HR1_N_ ensemble in the small interprotomer interfaces of pretriggered Env trimers, predominant HR1_N_ substates exist that resemble these Cluster 1 and 2 structures and exhibit a low level of helicity.

### Explanation of HIV-1 Env phenotypes

Changes in FPPR, HR1_N_ and HR1_C_ residues can result in altered PTC stability or in the shedding of the gp120 subunit^19,47–49^. We evaluated the ability of the HR1_N_ structures from the small interprotomer interfaces of the TFAR/Tri FPPR Envs to explain the observed viral phenotypes (Figure S9 and Table S2). Phenotypes associated with changes in the flanking FPPR or HR1_C_ regions were readily explained by all the TFAR/Tri FPPR models, consistent with the structural similarity of these regions. Examination of the phenotypes associated with changes in HR1_N_ residues differentiated the TFAR/Tri FPPR models. Three of the Cluster 1 HR1_N_ structures, t1k1.B, MPER-rich.B and t3.B, were consistent with all the observed phenotypes. The next tier of HR1_N_ structures (t2k7.F, Tri FPPR1.F, Tri FPPR2.F and t2k5-2.B) each had only a single unexplained phenotype. As the viral phenotypes are determined in the context of the PTC, the TFAR HR1_N_ structures that consistently explain the viral phenotypes are expected to share features with the PTC. In agreement with the bonding commonality analysis, the ability to explain the observed phenotypes of viral mutants indicates that several Cluster 1 (t1k1.B, MPER-rich.B, t3.B and t2k7.F) and Cluster 2 (Tri FPPR1.F and Tri FPPR2.F) structures resemble HR1_N_ substates present in the smaller interprotomer interfaces of the Env PTC.

We provide additional information on three examples of particular interest:

a. The PTC-stabilizing effects of the Q567K change^19,48,49^ are well explained in most Cluster 1 and Cluster 2 models by the formation of a bond between Lys 567 and Ser 110 in the α1 helix of the adjacent gp120 subunit. This bond is part of a network of interactions between the gp120 α1 helix and gp41 HR1_N_ residues (His 564, Lys 567) (Figure 4E). The PTC-stabilizing effect of the K574R change in the TFAR Env is explained by the interaction of Arg 574 with Glu 107 in the α1 helix (Figures 4D, 4E).
b. The S546D change in HR1_N_ destabilizes the PTC^49^. The S546D change potentially allows a salt bridge with Arg 542 to form, disrupting Arg 542 interactions with α9 on the adjacent subunit. Moreover, the Asp 546-Arg 542 “staple” would stabilize a helical extension of FPPR-HR1_N_ and promote opening of the interprotomer interface.
c. The observed phenotypes of gp120 shedding associated with changes in gp41 HR1_N_ residues^47^ are largely explained by bonding of those residues with either the cognate or adjacent gp120 subunit. For example, gp120 shedding results when the gp41 residues at the HR1_N_-HR1_C_ junction (Thr 569, Val 570 and Trp 571), which contact the cognate gp120, are individually altered to alanine^47^. The importance of these gp41 residues for interaction with gp120 is supported by the structures of two TFAR Env variants, MPER-rich and t2k5, that exhibit the largest opening angles between Protomers 2 and 3. In these Envs, the gp120.E subunit in Protomer 3 is displaced from gp41.F in a direction parallel to the trimer axis and away from the viral membrane. This displacement of gp120.E is also reflected in deviation of the HR1_C_ N-terminus (Figure 4D) and correlates with an adjustment of the gp120-gp41 interface involving gp120 Glu 114 and gp41 Thr 569, Val 570 and Trp 571. Glu 114 is a PTC-stabilizing residue^48^ and in the other TFAR/Tri FPPR protomers, contacts Thr 569 and Val 570. In Protomer 3 of the MPER-rich and t2k5 TFAR Envs, the gp41 Trp 571 side chain rotates, positioning the NE1 nitrogen of the indole ring within bonding distance of gp120.E Glu 114 OE1. Restructuring these bonds likely maintains the association of the gp120.E subunit with the Env trimer as Protomer 3 undergoes an extreme degree of opening. Nonetheless, the associated displacement of Protomer 3 results in a projection of the gp120.E V2 loop from the apical surface of the Env trimer (Figure 1D), a process that could influence the binding of V2q bNAbs.

### Antibody binding to asymmetric TFAR Env trimers

Binding of a single antibody molecule can inactivate a functional HIV-1 Env trimer^53^; therefore, asymmetric Env trimers with one or two large interprotomer interfaces are potentially vulnerable to neutralization. To evaluate whether the observed asymmetry in the TFAR Envs potentially affects antibody binding to the large interprotomer interface, we compared the docking of bNAbs and pNAbs to Protomers 2 and 3 of the MPER-rich and t2k7 trimer models. The epitopes from structural studies of antibody-antigen complexes were aligned to the Env trimer surfaces, and the virtual complexes were examined for clashes between the antibody and Env protein or glycan, as well as the membrane. Except for the b12 CD4-binding site (CD4BS) bNAb, which recognizes an occluded intermediate state^54^, and MPER-directed bNAbs, all bNAbs were predicted to access the large and small interprotomer interfaces of the TFAR trimers with minimal protein clashes (Figure 6A and data not shown). The CD4BS bNAbs VRC01, VRC03 and 3BNC117 encountered only minor clashes with glycans surrounding their epitopes (e.g., Asn 276) (Figure 6B). Other bNAbs (PG9, PGT145, PGT121 and PGT151) contact glycans that constitute part of their epitopes^12,55^. The binding of CD4BS antibodies of intermediate (b12) or poor (b13, F105) neutralizing potency to Protomer 3 was restricted by protein clashes as well as by clashes with glycans on the same or adjacent protomer. CD4 bound virtually to TFAR Protomer 3 without clashes, avoiding clashes with the Asn 262 and 301 glycans on the adjacent protomer that were observed for binding Protomer 2. MPER-directed bNAbs were predicted to clash with the peptide backbone and/or glycans of the Env trimer or with the viral membrane, consistent with their recognition of a CD4-induced Env conformation^13,14^. The pNAbs recognizing V3 or CD4-induced epitopes on gp120 encountered severe clashes with the peptide backbone or glycans. Thus, in these virtual complexes, the steric clashes that restrict pNAb binding apply to the large Protomer 2-3 interface in the MPER-rich TFAR Env. These docking results are consistent with the antibody binding profile of the TFAR Env on the surface of expressing cells or after solubilization in lipid-nanodiscs (Figure S1E).

**Figure 6.**
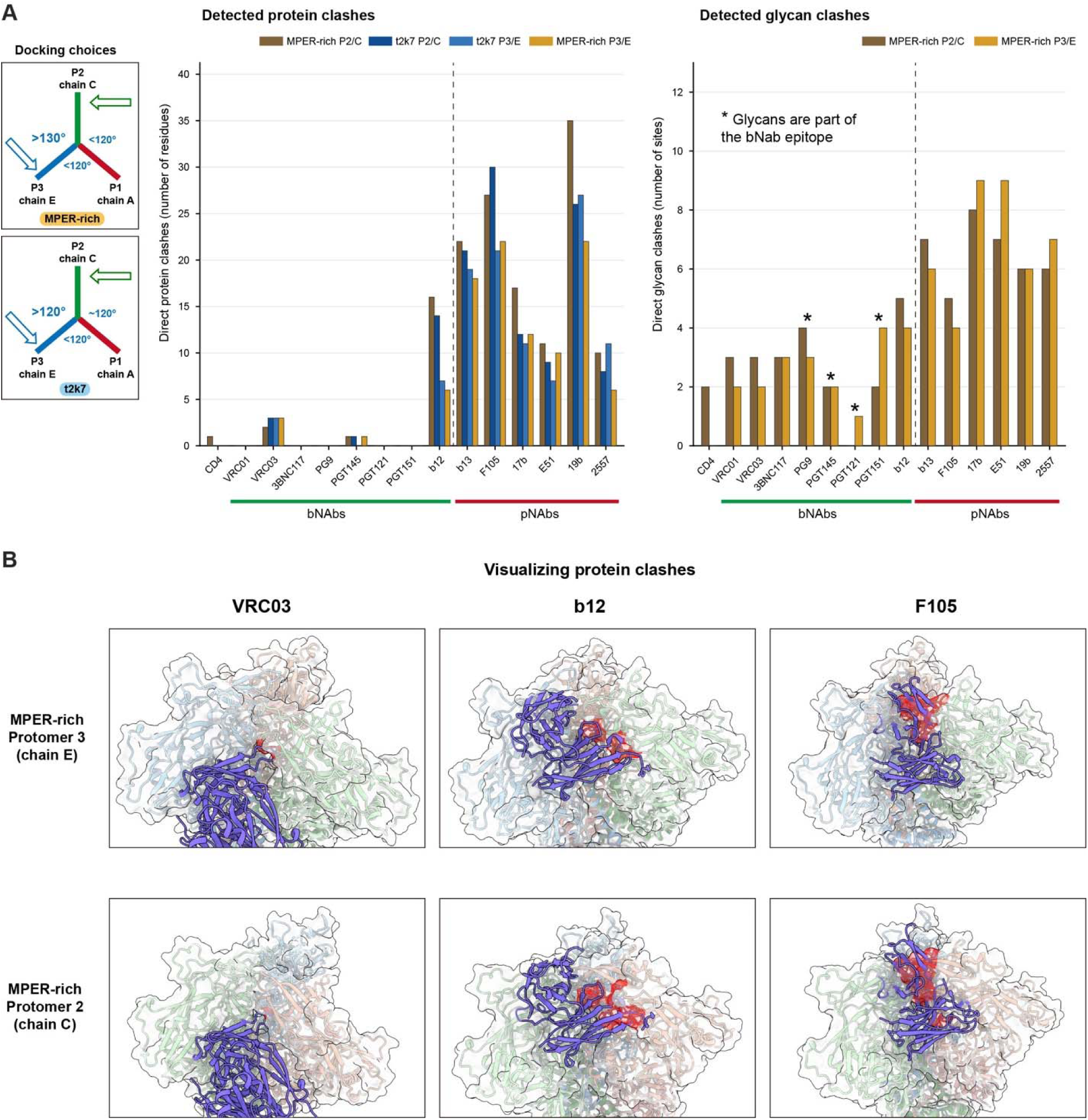
CD4 and antibody docking to asymmetric TFAR Env trimers. **(A)** CD4 and antibody Fabs were docked to gp120.C and to gp120.E in the small and large interprotomer interfaces, respectively, of the MPER-rich and t2k7 TFAR Envs. The graphs indicate the number of protein residues (left) or glycan sites (right) where van der Waals overlap > 0.6 Å was detected between the ligand and any Env protomer. Asterisks indicate bNAbs that recognize glycans as part of their epitope^55^. Note that CD4 binding is potentially affected by glycans on the adjacent protomer in the small interprotomer interface but not in the large interprotomer interface of the MPER-rich TFAR Env. Note also that the large interprotomer interface in the TFAR Env trimers discriminates between bNAbs and pNAbs. Of the bNAbs, b12, which recognizes an occluded intermediate conformation^54^, exhibited the biggest difference in protein clashes between the large and small interprotomer interfaces. **(B)** The Fab fragments (dark blue) of the indicated CD4BS antibodies (VRC03 [bNAb], F105 [pNAb] and b12 [intermediate neutralizing potency]) were docked to either Protomer 3 (gp120.E) or Protomer 2 (gp120.C) of the MPER-rich TFAR Env (model and surface). Env residues involved in protein clashes are colored red.

## Discussion

The metastable PTC of the HIV-1 membrane Env serves as the starting point for virus entry and represents a key target for intervention by small molecules and antibodies. We studied the HIV-1 TFAR Env, which contains multiple naturally occurring polymorphisms that stabilize the PTC^19^. Based on viral phenotypes, the TFAR Env has a more stable PTC than previously studied cleaved membrane Envs, including the wild-type HIV-1_AD8_ Env and moderately PTC-stabilized derivatives, AE2 and Tri FPPR^19,48,49^. We solved cryo-EM structures of five classes of membrane TFAR Envs complexed with the PTC-stabilizing entry inhibitor BMS-806^39^ and solubilized in sulfo-cubipol-lipid nanodiscs. The TFAR Env trimers exhibit a unique asymmetric architecture distinct from that of previously studied cleaved membrane Envs, which are thought to assume a default intermediate state (DIS)^35,36^. Several observations support the assertion that the TFAR Env trimer structures represent pretriggered conformations. First, all TFAR Env trimers have two small interprotomer interfaces with non-helical HR1_N_ regions, in contrast to the two large interfaces with helical HR1_N_ regions previously seen in solubilized membrane HIV-1 Env variants^35,36^. The correlation between HR1_N_ helicity and the Env interprotomer opening angle, as well as the contribution of long HR1_N_ helices to the formation of the downstream 6HB^4,5^, supports the placement of the non-helical HR1_N_ structures earlier in the entry pathway (Figure 7). Second, the studied HIV-1 membrane Envs, regardless of cleavage or degree of PTC stabilization, exhibit asymmetric trimer architectures that can be interconverted by rotations of the Env protomers around the trimer axis^34–36^. Conversion among the asymmetric TFAR and AD8/AE2/Tri FPPR Envs involves coordinated rearrangements in the gp120 and gp41 subunits that are much smaller than the dramatic translations of the Env subunits away from the trimer axis induced by CD4 binding^8,9^. This suggests that the conformations represented by the TFAR and AD8/AE2/Tri FPPR Env trimers are upstream of the full CD4-bound state. Third, even the largest interprotomer interface of the TFAR Envs can sterically restrict the binding of pNAbs. Access to bNAbs, except for b12 that recognizes an occluded intermediate state^54^ and MPER bNAbs that recognize the CD4-bound state^13,14^, was relatively unaffected by TFAR Env asymmetry. Thus, the large interprotomer opening angles observed in the TFAR and AD8/AE2/Tri FPPR Envs can facilitate the binding of CD4 without permitting access to known pNAbs. Lastly, the structures of TFAR Envs explain viral phenotypes indicative of PTC stabilization, PTC destabilization and subunit association.

**Figure 7.**
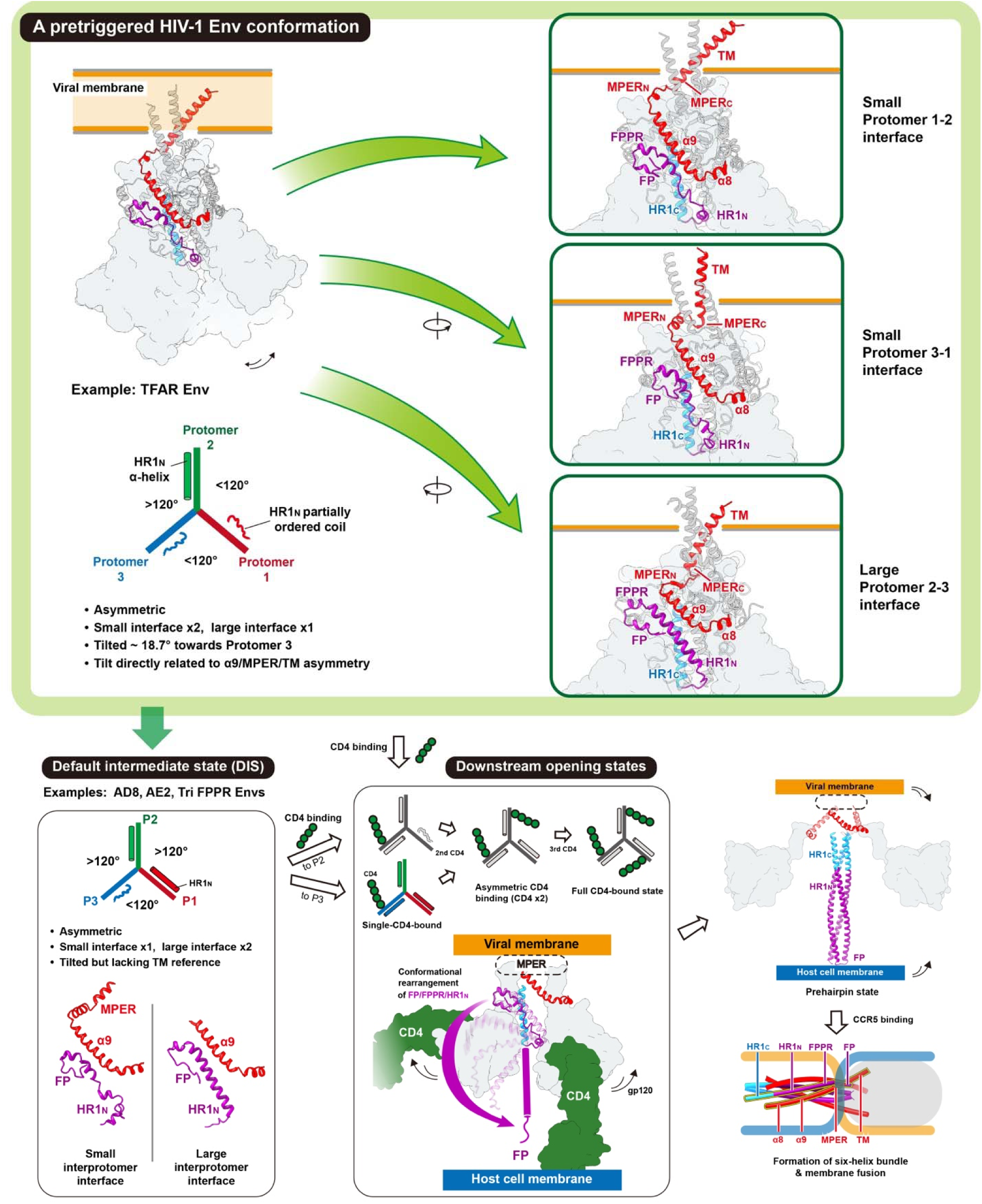
An asymmetric pretriggered HIV-1 membrane Env conformation. TFAR HIV-1 Env trimers are stabilized in a pretriggered conformation (PTC)^19^, which represents the starting point for virus entry into host cells. Like all TFAR Envs, the MPER-rich TFAR Env (shown in the upper panel) is asymmetric, with one large and two small interprotomer interfaces. The 18.7° tilt of the MPER-rich TFAR Env with respect to the nanodisc membrane is allosterically coupled to asymmetry in multiple dynamic gp41 elements that span the interprotomer interfaces (shown in the insets from three perspectives). These gp41 elements comprise two groups on the adjacent protomers: 1) FP, FPPR and HR1_N_ (purple) and HR1_C_ (cyan), which during the course of virus entry rearrange into the long HR1 helix; and 2) α8, α9, MPER_N_ and MPER_C_, which will rearrange into the HR2 helix^4,5^. Within each protomer of the asymmetric PTC, the dynamic MPER and HR1_N_ gp41 regions exhibit different degrees of progression towards helical constituents of HR2 and HR1, respectively. Schematic representations of the Env trimer along the pseudosymmetry axis are from the perspective of the viral membrane; the gp41 HR1_N_ region in each protomer is depicted as a helix or a partially ordered coil. Of note, even the large (P2-P3) interprotomer interface of the TFAR Env can limit the access of poorly neutralizing antibodies. The transition of the PTC into the DIS results in two large interprotomer interfaces that, in conjunction with Env tilt, may facilitate binding to the CD4 receptor on the target cell membrane^35,45^. Note that the binding of one or two CD4 molecules to the DIS can trigger the helical transformation of all three HR1_N_ regions, accounting for the observation that not all three Env protomers need to engage CD4 to allow HIV-1 entry^40^. Large-scale changes in Env conformation induced by CD4 displace the gp120 subunits away from the trimer axis, facilitate CCR5 binding, and expose the long HR1 coiled coil^1,3,7–10^. HR2 interaction with HR1 forms the six-helix bundle, fusing the viral and target cell membranes^1,3–5^.

The MPER-rich TFAR Env structure reveals the interprotomer relationships between MPER/α9 and FPPR/HR1_N_ that allosterically couple Env tilting in the membrane to Env interprotomer opening angles (Figure 7). Cryo-electron tomography measurements indicate that most HIV-1 Envs on virions are tilted with respect to the membrane normal, with a median tilt of 17.8°, close to the 18.7° tilt of the MPER-rich TFAR Env in the nanodisc membrane^44,45^. The tilt of the MPER-rich TFAR Env towards Protomer 3 is accommodated by asymmetry in the Env ectodomain, with the secondary structure of MPER_N_ and the boundaries of the MPER_C_ and α9 helices varying in each of the protomers. Tilt-associated shortening of the C-terminus of the α9.F helix in Protomer 3 liberates the FPPR.D helix on the adjacent Protomer 2. FPPR.D disengagement relaxes the restraints on HR1_N_.D, which assumes a long helical conformation within the large interprotomer interface. Thus, Env tilt not only primes the FPPR-HR1_N_ helix in Protomer 2 for transformation into HR1, but also launches the elongation of MPER_C_ and the rearrangement of the other components of HR2 in Protomer 3. Either spontaneously or after CD4 binding, Envs with a single large interprotomer interface might transit to the DIS via intermediates such as those observed in the t1k1 and t2k7 TFAR Env structures (Figure S7B). CD4 binding is sterically favored in the large interfaces of these asymmetric trimers and may also be positively affected by Env tilting. Env trimers bound to CD4 on a target membrane have been shown to tilt a median of 18.9° with respect to the viral membrane ; the coincidence with the TFAR Env tilt in the nanodiscs raises the possibility that the unliganded virion Env is preconditioned to engage membrane CD4 optimally. In multiple ways, Env tilting and the ensuing asymmetry of the pretriggered Env trimer prime its transformation into downstream states on the entry pathway.

The enhancement of intra-trimer diversity afforded by Env asymmetry may be advantageous to a persistent virus like HIV-1. Asymmetric Envs could present multiple interprotomer interfaces to the host immune system, raising barriers to the elicitation of bNAbs that require precise angles of approach or whose epitopes span Env protomers. Rational design of entry inhibitors and Env immunogens should take into account the existence of asymmetric trimers in the functional Env population. The Env changes used to stabilize the PTC in the TFAR Envs may assist efforts to design immunogens that mimic native Envs.

## Methods

### HIV-1 Env

Compared with the HIV-1_AD8_ Env from which it was derived, the TFAR Env contains eight changes (K59A, Q114E, A532V, I535M, L543Q, Q567K, K574R and A582T) that stabilize the pretriggered conformation (PTC) of the membrane Env^19^. The Asp 718 (Kpn I)-Bam HI *env* fragment encoding the TFAR Env was inserted into the corresponding sites of the pSVIIIenv plasmid expressing the HIV-1_HXBc2_ Env and Rev proteins. Thus, the TFAR Env contains a signal peptide and the carboxy-terminal portion of the cytoplasmic tail from the HIV-1_HXBc2_ Env. The TFAR Env has a Gly-Gly-Gly-(His)_6_ tag at its carboxyl terminus. HIV-1 Env amino acid residues are numbered according to standard convention^80^.

### Antibodies

Broadly neutralizing antibodies were kindly supplied by Dennis Burton (Scripps), Peter Kwong and John Mascola (Vaccine Research Center, National Institutes of Health), Barton Haynes (Duke) and Hermann Katinger (Polymun). The poorly neutralizing antibodies 19b (against the gp120 V3 region) and F240 (against a gp41 Cluster I epitope) were obtained from James Robinson (Tulane University) and Marshall Posner (Mount Sinai Medical Center), respectively. In some cases, the anti-Env antibodies were obtained through the NIH HIV Reagent Program.

### Reagents

BMS-378806 (herein called BMS-806) was purchased from Selleckchem. Superflow Ni-NTA was purchased from Bio-Rad. Sulfo-cubipol was purchased from Cube Biotechnology. Fluorinated octyl maltoside (FOM) was purchased from Anatrace.

### Env-expressing cell line

To establish human A549 lung epithelial cells (ATCC) inducibly expressing Rev and TFAR Env, A549 cells constitutively expressing the reverse tet transactivator (rtTA) were transduced with HIV-1-based lentivirus vectors transcribing a bicistronic mRNA comprising *rev* and *env* and two selectable marker genes (puromycin and enhanced green fluorescent protein [EGFP]) fused in-frame with a T2A peptide-coding sequence^34–36^. In the transduced cells, Env expression is controlled by the Tet-responsive element (TRE) promoter and tet-on transcriptional regulatory elements. Env expression was induced by treating the cells with 2 µg/mL of doxycycline. The Env-expressing cells were enriched by fluorescence-activated cell sorting for the co-expressed EGFP marker. The polyclonal A549 cell lines inducibly expressing the TFAR Env (Kappes laboratory number D1715, herein designated A549-TFAR cells) were grown in DMEM supplemented with 10% fetal bovine serum (FBS) and penicillin-streptomycin. All cell culture reagents were purchased from Life Technologies.

### Env production and purification

A549-TFAR cells were induced to express Env by culturing for 48 h in medium containing 2 µg/ml doxycycline. The cells were then incubated with 5 mM EDTA in 1x PBS at 37°C until the cells detached from the tissue culture plates. The cells were pelleted, resuspended in 1x PBS, and centrifuged at 1,500 x g for 10 min. The cell pellet was resuspended in homogenization buffer (10 mM Tris-HCl [pH 7.4], 250 mM sucrose, 1 mM EDTA and a cocktail of protease inhibitors [Roche Complete EDTA-free tablets]). The cell suspension was transferred to a glass Dounce homogenizer and the cells were homogenized with 250 strokes at room temperature. The homogenate was spun at 1,000 x g for 10 min at 16°C. The supernatants were centrifuged at 10,000 x g for 10 min at 16°C. The supernatants were spun again at 100,000 x g for 35 min at 16°C. The pellet, representing the purified membrane fraction, was resuspended in 1x PBS to a final concentration of 14 mg of wet membrane per ml of 1x PBS. The membranes were then lysed in sulfo-cubipol solubilization buffer (1x PBS, 0.5% sulfo-cubipol and 1x protease inhibitor cocktail [Roche Complete EDTA-free tablets]) for 10 min at room temperature. The suspension was centrifuged for 25 min at 100,000 x g at 16°C. The supernatant was incubated with a small volume of preequilibrated Ni-nitrilotriacetic acid (NTA) beads for 1.5 h on a rotating platform at room temperature. The mixture was transferred to an Eco-column (BioRad) and washed with 30 bed volumes of washing buffer (20 mM Tris-HCl [pH 8.0], 100 mM (NH_4_)_2_SO_4_, 1 M NaCl, 30 mM imidazole). The TFAR Env was eluted with 10 bed volumes of elution buffer (1x PBS, 250 mM imidazole). The eluate was dialyzed against 1x PBS containing 2.5% glycerol.

The uncleaved TFAR Envs and gp41 stumps in the preparation were counterselected by incubation with 40 µg/ml of the 19b antibody and 40 µg/ml of the F240 antibody and 200 μl of Protein A-Sepharose beads at room temperature for 30 min. The mixture was applied to an Eco-Column (BioRad) and the eluate was incubated with 200 μl Protein A-Sepharose beads alone to remove residual antibodies.

### Analysis of AE2 Env glycopeptides

For glycosylation analysis, the TFAR Env was prepared as described above. The Env sample was counterselected with the 19b and F240 antibodies followed by incubation with Protein A-Sepharose beads and directly used (without dialysis) for glycosylation analysis, as described previously^35^.

### Antigenicity of the purified TFAR Env in lipid-nanodiscs

The TFAR Env was purified as described above, except that counterselection with the 19b and F240 pNAbs was omitted. The purified TFAR Env in sulfo-cubipol-lipid nanodiscs was incubated with antibodies together with Protein A-Sepharose beads for one hour at 4°C. The precipitated Envs were analyzed by Western blotting with a 1:5000 dilution of a goat anti-gp120 polyclonal antibody (Thermo Fisher) and 0.5 μg/ml 4E10 anti-gp41 antibody (Polymun). Secondary antibodies were an HRP-conjugated rabbit anti-goat antibody (Thermo Fisher) and HRP-conjugated goat anti-human IgG antibody (Santa Cruz), respectively. An aliquot of the purified TFAR Env-sulfo-cubipol-lipid nanodisc was Western blotted in parallel to provide the Input sample for comparison.

### Antibody recognition of cell-surface TFAR Env

Doxycycline-induced A549-TFAR cells were washed twice with washing buffer (1x PBS plus 5% FBS). Cells were resuspended after treatment with 5 mM EDTA and divided into equal parts for immunoprecipitation with different antibodies. Aliquots of the cells were incubated with antibodies (10 µg/ml) for one hour at room temperature. After washing once in 1x PBS, the cells were lysed in CA-630 lysis buffer (1x PBS, 1% CA-630, 1x protease inhibitor cocktail (Roche)) for 5 min at room temperature with gentle agitation. The lysates were cleared by centrifugation at 13,200 x g for 10 min at room temperature, and the clarified supernatants were incubated with 10 μl Protein A-Sepharose beads (25 mg/ml in PBS) for one hour at room temperature. The beads were pelleted (1,000 rpm for 1 min) and washed three times with final wash buffer (5x PBS, 0.5% NP-40). The beads were suspended in 2x lithium dodecyl sulfate (LDS) sample buffer containing 100 mM DTT, boiled, and analyzed by Western blotting as described above.

For analysis of total Env expression in the cells, samples of the clarified lysates from control cells that had not been incubated with antibody were saved and analyzed by Western blotting as described above (these are referred to as the “Input” samples).

### Cryo-EM specimen preparation

For single-particle cryo-EM analysis, BMS-806 and FOM were added to the purified TFAR Env-sulfo-cubipol-lipid complexes at final concentrations of 10 µM and 0.009%, respectively, before cryo-plunging. A 3-µl drop of 1-2 mg/ml Env solution was applied to a glow-discharged UltrAufoil R1.2/1.3 300 mesh Gold grid (Electron Microscopy Sciences), blotted for 2 sec, and then plunged into liquid ethane and flash-frozen using an FEI Vitrobot Mark IV.

### Cryo-EM data collection

Cryo-grids were screened and qualified grids were imaged in a 300-kV Titan Krios microscope (Thermo Fisher) equipped with a Gatan Bio-Quantum energy filter, at a nominal magnification of 105,000 times. Coma-free alignment and parallel illumination were manually optimized prior to data collection. Cryo-EM data for the TFAR Env were collected on the K3 Summit direct electron detector (Gatan) at a pixel size of 0.736 Å in a super-resolution counting mode, with an accumulated dose of 50.015–64.305 electrons/Å^2^ across 47 frames per movie.

With defocus ranging from –0.8 to –2.5 μm, a total of 20,685 untilted, 8,973 45°-tilted and 23,106 35°-tilted movies were acquired.

### Cryo-EM data processing

### Movie preprocessing and particle selection

Movie stacks were motion-corrected and dose-weighted using MotionCor2 v1.6.3^56^. Micrographs were initially screened in the EMAN2 v2.91 interface^57^, where images showing grid defects or contamination were discarded (Figure S2). Defocus was estimated for each tilt angle with patch CTF estimation in CryoSPARC v4.3.0^58^. The untilted and 45°-tilted datasets were then combined. Iterative autopicking used DeepEM v1.0^59^, a deep-learning particle extraction program, which was trained using user-supplied positive and negative references. Particles extracted at 2.944 Å per pixel were cleaned by 2D classification in CryoSPARC^58^, yielding 468,503 particles. These particles were further purified by heterogeneous classification and an additional round of 3D classification in RELION 3.0^60^ on 2-fold-binned data, which produced three classes. One class with clear MPER density was auto-refined in RELION 4.0^60^ with spIsoNet v1.0^42^ assistance to mitigate preferred particle orientation; the reconstruction from 72,616 particles showed well-defined MPER density and was used as the template for a second, larger round of particle picking.

A supplementary set of 35°-tilted micrographs was motion-corrected and CTF-estimated as described above^56–58^ and then subjected to template picking in CryoSPARC^58^, using 2D templates projected from the map obtained in the preceding stage and lowpass filtered to 15 Å and 10 Å. Duplicate-free particles extracted at 2.944 Å per pixel were cleaned using the same procedure as in the preceding stage (2D classification and heterogeneous refinement), yielding 1,235,876 particles. The 468,503 particles picked in the first stage were added to this set, giving a combined total of 1,704,379 particles. The combined set was aligned by non-uniform refinement in CryoSPARC^58^ on 2-fold-binned data and showed pronounced orientation bias. Several rounds of 3D classification were then used to remove classes with distinctly lower resolution or poor conformational integrity. The remaining 1,566,615 particles were used as input for two routes of focused 3D classification and refinement to define the density of the membrane-proximal regions (MPER and TM) of the TFAR Env (Figure S2 and see below).

### MPER-focused 3D classification and subset refinement

Route 1 began with 3D classification in RELION^60^, which produced four classes: two with resolutions slightly better than 4 Å and two with resolutions worse than 5 Å. The class of 654,931 particles (all-MPER) with outstanding MPER density was retained and passed to a finer, MPER-aware 3D classification that continued to concentrate the MPER and nanodisc signal. A subgroup of 199,565 particles was selected for spIsoNet-assisted auto-refinement^42^ and MPER-focused CryoSieve v1.2.8 filtering^43^, which reduced the population to 95,218 particles with improved local resolution.

Route 2 began with several classification jobs without alignment. The largest job (CLASS-10) utilized the upstream set of 1,704,379 particles without a mask and produced ten classes. The only class with explicit MPER density was combined with the other classes showing superior MPER density in three further jobs that varied mask tightness and class number. Finally, we applied a voting procedure, retaining the particles that appeared in at least three of the four jobs. This left 125,276 particles, for which auto-refinement reached 3.18 Å.

The 95,218 and 125,276 particles from routes 1 and 2, respectively, were combined into a duplicate-free set of 182,838 particles for the final reconstruction stage. As before, spIsoNet-assisted auto-refinement^42^ followed by MPER-focused CryoSieve processing^43^ was used to select an optimal subset. Final auto-refinement at 0.736 Å per pixel optimized the angular assignments and yielded a 3.07 Å map from 51,524 particles with well-resolved MPER and TM density. The local resolution of the MPER approached 3 Å, comparable to that of the ectodomain, and high-resolution density extended across 10 residues of the TM segments in Protomers 1 and 2. The final reconstruction was designated the MPER-rich class.

In the MPER-rich branch, nanodisc-focused CryoSieve processing^43^ was also applied to the auto-refined set of 654,931 particles (all-MPER), producing a reconstruction with well-defined density for the nanodisc perimeter. Density putatively attributed to the sulfo-cubipol copolymer was distinguishable in the locally improved signal, with the unbalanced density circling the TM helices indicating a distinct asymmetry in the interaction with the membrane. The nanodisc signal was particularly weak around the TM helix of Protomer 3 (chain F).

### HR1_N_-focused 3D classification and subset refinement

The CLASS-10 classification also returned subclasses that differed mainly in the richness of HR1_N_ density (Figure S2). The strongest and most helical HR1_N_ density in all these subclasses was located between Protomers 2 and 3; viewed from the viral membrane, the interface between Protomers 3 and 1 lay counterclockwise from the Protomer 2-Protomer 3 (P2-P3) interface. In subclasses 1 and 9, the HR1_N_ density in the P3-P1 interface was stronger than in the P1-P2 interface; these subclasses were designated t1k1 and t1k9, respectively. Subclasses 5 and 7 showed HR1_N_ density better in the P1-P2 interface than in the P3-P1 interface and were named t2k5 and t2k7, respectively. Another subclass presented solid and more balanced HR1_N_ density in the P1-P2 and P3-P1 interfaces and was designated t3. These subclasses were processed by a similar pipeline comprising spIsoNet-assisted auto-refinement and CryoSieve filtering^42,43^ to select an optimal subset for global refinement. The t1k1 subclass required an intermediate 3D classification without alignment to reduce the major HR1_N_ heterogeneity in Protomer 3. The final resolutions were 3.65 Å, 3.38 Å, 3.09 Å, 3.08 Å and 3.14 Å for t1k1, t1k9, t2k5, t2k7 and t3, respectively. The t1k9 map showed pronounced local flexibility around gp41 in Protomer 3 and the neighboring region.

From the same upstream pool of 1,566,615 particles, 3D classification without alignment using a global mask defined a predominant class containing 784,080 particles. As described above, spIsoNet refinement and CryoSieve selection^42,43^ produced an elite subset of 205,542 particles, and a subsequent auto-refinement raised the resolution to 3.16 Å. The ectodomain of this predominant class closely resembled that of the MPER-rich reconstruction, but the MPER density was poor and the TM density was not stable.

### Atomic model building, refinement and validation

The atomic model of the MPER-rich class was built from a CryoAtom prediction^63^ based on the raw reconstruction map, which provided a starting model for the C-terminal gp41 ectodomain, a region that was poorly resolved in previous structures^35,36^. The ectodomain sequence register was assessed and improved using a ModelAngelo prediction^64^ as a reference. Env glycans were added and refined manually in Coot 0.9.8.96^65^ using the ‘N-linked glycan addition’ tool in the ‘Glyco’ module. Overall refinement was performed with ‘real_space_refine’ in Phenix 1.21.2,^66,67^ and geometry outliers identified by MolProbity^68^ were corrected manually in Coot. Molecular visualization and preparation of map and model figures used UCSF ChimeraX 1.11.1^69^ and PyMOL 3.1.6.1; ChimeraX was also used for volume segmentation and mask generation.

The models for the other conformational classes were built using the same strategy. The final high-resolution maps obtained before and after CryoSieve selection^43^ were supplied to ModelAngelo and CryoAtom^63,64^, local fragments were optimized among the candidate models, and complete models were assembled to agree with the unprocessed density maps. The optimized starting models were then subjected to real-space refinement in Phenix with geometric restraints to limit overfitting^66,67^. Glycans were not modelled for these MPER-poor TFAR subclasses.

The HR1_N_ atomic models in Protomers 1 and 3 were reconstructed using a systematic pipeline that began with local extraction and masked CryoSieve processing^43^ of the auto-refined parental dataset for each class (199,565 particles for the MPER-rich class and the datasets obtained by 3D classification for the other classes). HR1_N_-focused sieving improved the local density sufficiently for model building (Figure S8). Several candidate maps were generated for each conformation by varying the CryoSieve mask and were supplied to CryoAtom^63^. Candidate fragments were inspected manually for sequence-register errors and chain breaks and refined in Coot^65^ using ‘Real Space Refine Zone’ to obtain the optimal backbone trace. Although subset optimization improved HR1_N_ map quality, the domain in general remained heterogeneous, and sidechain conformations were assigned with lower confidence compared with the mainchain register. For Protomer 1 of the MPER-rich and t2k5 classes, an alternative HR1_N_ backbone trace was identified from secondary density visible at a lower contour level and was designated t2k5-2. This conformation was predicted and fitted manually to maps that were lowpass filtered to 4.5 Å.

Orientation bias was assessed with the Orientation Diagnostics job in CryoSPARC v5.0.6^58^. For the MPER-rich reconstruction, the job calculated 3,072 conical and toroidal FSC curves, cFAR, tFAR and Relative Signal by viewing direction, and generated a 3DFSC volume; the conical FSC/3DFSC analysis follows Tan *et al.*^70^. The job also summarized Fourier-space sampling with SCF*, as described by Baldwin and Lyumkis^71,72^.

The refined atomic models of the MPER-rich, t1k1, t2k5, t2k7 and t3 states were assessed in Phenix^66^, including its integrated MolProbity analysis^68^. Model geometry was evaluated from bond-length and bond-angle root-mean-square deviations, the all-atom clashscore, Ramachandran statistics and sidechain rotamer statistics. Model–map agreement was assessed against the corresponding full cryo-EM maps using model–map FSC and map–model correlation coefficients. For the MPER-rich model, per-residue correlation coefficients were also calculated in Phenix^66^, and atomic Q-scores were calculated with MapQ 2.9.7^73^, using a reference Gaussian σ of 0.4 Å and averaged over the non-hydrogen atoms of each residue. The MPER-rich clashscore included the modelled glycans and three BMS-806 ligands; the other four models contained protein only. Validation statistics are reported in Table S1.

### Published model refinement and AlphaFold 3 prediction

Previously published coordinate models were revised against their corresponding cryo-EM density maps: AD8^35^, AE2^35^, Tri FPPR1 and Tri FPPR2^36^, 7SC5^78^, 6OLP^27^ and 5FUU^32^. Chain identifiers in the revised 6OLP and 5FUU models were standardized to the convention used for the TFAR models, where the only gp41 chain bearing the extended HR1_N_ helix was designated chain D. Starting models were generated with CryoAtom^63^ and ModelAngelo^64^ and were subsequently refined in Phenix^66,67^, with particular attention to the protein backbone. Additional manual fitting and refinement were performed in Coot for HR1_N_ in 7SC5 and for chains B and D of 6OLP. The Tri FPPR1 and Tri FPPR2 models were revised from the deposited structures 9JKF and 9JKG, respectively.

AlphaFold 3 (version 3.0.0)^50^ was used to predict the TFAR Env trimer in the presence of BMS-806. Residues were numbered according to the sequence-alignment convention used for the MPER-rich model and the other fitted Env structures. The input comprised three copies of the 478-residue gp120 subunit spanning aligned residues 31–508 (chains A, C and E) and three copies of a truncated 192-residue gp41 segment spanning residues 511–702 (chains B, D and F). Three copies of BMS-806 were supplied as SMILES strings (ligand chains G–I). Predictions were generated with four random seeds (33299, 55, 798 and 6361) and five samples per seed. The resulting 20 models were ranked by the AlphaFold 3 ranking score, and the highest-ranked model (seed 6361, sample 3; ranking score 0.854; pTM 0.83; ipTM 0.82; mean pLDDT 80.21) was selected and named ‘AF3’ for subsequent analysis.

### EnsembleFlex conformational clustering of gp41 HR1_N_ structures

Conformational relationships among 25 gp41 chains were analysed with EnsembleFlex v1.0.0^51^, using its Bio3D-based ensemble-analysis workflow^74^. The analysis yielded eight consensus clusters, five of which are examined in the main text (Figures S6 and S7A). We note that the clustering reports structural similarity rather than a temporal trajectory, and cluster numbers are nominal identifiers without ordinal meaning.

Chain-specific monomers were extracted from the structural models and restricted to the common, continuously numbered gp41 segment spanning residues 520–655. The analysis shown in Figure S6 contained 25 monomers: MPER-rich.B, MPER-rich.F, 5FUU.B, 5FUU.D, 5FUU.F, 6OLP.B, 6OLP.F, 7SC5.B, 7SC5.D, 7SC5.F, AE2.F, AF3.B, AF3.D, AF3.F, t1k1.B, t1k1.F, t2k5.B, t2k5.F, t2k5-2.B, t2k7.B, t2k7.F, t3.B, t3.F, Tri FPPR1.F and Tri FPPR2.F. The structures were superposed with the Bio3D procedure^74^ implemented in EnsembleFlex. Their sequences and coordinate sets were then aligned with pdbaln using the msa R/Bioconductor package^75^, and alignment positions containing gaps were omitted from coordinate- and torsion-based calculations. Seven complementary structural partitions were calculated, in the order displayed in Figure S6A: (1) pairwise backbone RMSD; (2) pairwise all-heavy-atom RMSD; (3) principal-component analysis (PCA) of backbone Cartesian coordinates; (4) PCA of all-heavy-atom Cartesian coordinates; (5) PCA of backbone torsion-angle coordinates; (6) uniform manifold approximation and projection (UMAP)^76^ of backbone Cartesian coordinates; and (7) PCA of all-heavy-atom intramolecular distance matrices. Because the input structures had already been superposed, no additional least-squares fitting was applied during the RMSD or Cartesian-coordinate PCA calculations (fit = FALSE). All-atom coordinate sets were generated with Bio3D read.all; Cartesian all-atom PCA used singular-value decomposition with gap removal, and the distance-matrix analysis used dm(all.atom = TRUE) followed by pca.array. For each PCA representation, Euclidean distances were calculated in the PC1–PC2 subspace.

UMAP was run in two dimensions using Euclidean distance, three nearest neighbours, a minimum distance of 0.1 and a fixed random state of 123; Euclidean distances were then calculated between the two-dimensional UMAP coordinates. Each of the seven distance representations was subjected to complete-linkage hierarchical clustering and cut at k = 8. The resulting 25 × 7 table of method-specific cluster assignments was used to construct the cluster-attribution heat map in Figure S6A; its row and column dendrograms were obtained by complete-linkage clustering with Euclidean distance on the attribution matrix and its transpose, respectively. These dendrograms were used only to order the display; because the cluster IDs are nominal, Euclidean distances between their numeric values were not interpreted as structural distances.

To obtain a label-invariant consensus across the seven partitions, a co-assignment similarity was calculated for each pair of structures as the fraction of methods that assigned them to the same cluster:^77^

*C_ij_* = (1/7) ∑_m=1_^*7*^ ׈ (*g_im_* = *g_jm_*)

where *g_im_* denotes the cluster assigned to structure *i* by method *m*. *C_ij_* therefore ranges from 0 to 1, with a diagonal fixed at 1. Average-linkage hierarchical clustering was applied to the dissimilarity matrix 1 − C, and the resulting tree was cut at k = 8 to define the consensus clusters. The same tree orders the rows and columns of the co-assignment matrix in Figure S6B, and the coloured marginal bars indicate the eight consensus-cluster assignments. The root inset is a display-only enlargement of dendrogram heights 0.985–1.000 that retains the untransformed merge heights (h = 1.000000 and 0.991837) and does not alter the tree, leaf order or co-assignment values. The consensus dendrogram was also used to construct the network representation in Figure S7 from branch-length-derived pseudodistances. Analyses were performed in R 4.3.3 with Bio3D 2.4-5, Bio3D-core 2.5-0.9000, msa 1.34.0, umap 0.2.10.0 and pheatmap 1.0.13. Final heat maps were rendered at 300 dpi, with editable SVG versions generated using svglite 2.2.2. Only display labels and graphical styling were changed during preparation of the final figure; the cluster assignments, distance calculations, linkage procedures, consensus cut and matrix values were unchanged. Secondary structures were calculated from the atomic coordinates using the Kabsch–Sander DSSP algorithm implemented in UCSF ChimeraX v1.11.1 (chimerax.dssp.compute_ss).

### Interchain contact analysis and contact commonality

Interchain contacts were defined as all-atom distances below 4.1 Å between HR1_N_ source residues 545–571 and any atom of a surrounding chain. Contacts were grouped into four partner bands: cognate gp120, gp120 of the counterclockwise-adjacent protomer, gp41 of the counterclockwise-adjacent protomer, and gp41 of the clockwise-adjacent protomer (The directionality is based on viewing the Env trimer from the viral membrane.). Phenotypes of reported Env substitutions were assigned to source residues from the published data^19,47–49^ summarized in Table S2 or from experiments performed for this study according to the methods in reference 19.

The commonality of bonding among the HR1_N_ regions of the Env classes/chains was evaluated as follows. The interchain contact residues < 4.1 Å away from each source residue spanning Leu 545-Trp 571 were determined, as described above, for two groups of Env classes/chains: those associated with smaller interprotomer opening angles and those associated with larger interprotomer opening angles. The number of times that the identical contact residue was used within a group was assigned a number, c. For each Env class/chain, the raw commonality score represents the sum of the c values for all residues 545-571 that share the identical contacts. The commonality scores for the smaller and larger interprotomer interfaces were normalized to account for the differences in the number of Env classes/chains in their groups (14 and 11, respectively).

### Virtual antibody and CD4 accessibility analysis

To assess the steric accessibility of the interfaces varying in opening angles, antibody- and CD4-bound Env structures 3JWO (CD4), 5FYK (VRC01), 3SE8 (VRC03), 4JPV (3BNC117), 7T77 (PG9), 6NIJ (PGT145), 5CEZ (PGT121), 5FUU (PGT151), 2NY7 (b12), 3IDY (b13), 3HI1 (F105), 2NXY (17b), 6U0L (E51), 9MMJ (19b) and 3MLR (2557) were superposed onto the gp120 chains C and E of the MPER-rich and t2k7 TFAR Env trimers using UCSF ChimeraX MatchMaker. For each virtual complex, protein clashes were defined between ligand and acceptor backbone atoms by a raw van der Waals overlap >0.6 Å, without a hydrogen-bond allowance and excluding the acceptor chain used for alignment. Glycan clashes were evaluated using all heavy atoms in ligand and glycan with the same >0.6-Å threshold.

### Interprotomer opening-angle measurement

Interprotomer opening angles were measured using the angle_between_domains command in PyMOL (https://www.pymol.org). For each model, the calculation range comprised gp120 residues 31–508 and gp41 residues 517–658 in each protomer, and the gp120 and gp41 angles were evaluated separately for each of the three interprotomer interfaces. Angles were measured for all 12 Env models, giving 36 interface angle pairs, and were assigned an interface class (P1–P2, P2–P3 and P3–P1) (Figures S5A–S5C).

### Statistics and Reproducibility

The relationships involving Env interprotomer opening angles and gp41 HR1_N_ conformations shown in Figures S5A–S5C were evaluated by Spearman rank order correlations with two-tailed P values. A t-test was used to evaluate the differences between the opening angle groups in Figure S5D.

Movies were collected from three independent preparations of TFAR Env to create the datasets used for cryo-EM structure determination. The reconstructions of all final TFAR Env classes utilized particles derived from all three independent datasets (Figure S2 and Methods).

## Data Availability

Cryo-EM maps have been deposited in the Electron Microscopy Data Bank under accession codes EMD-85060, EMD-85095, EMD-85098, EMD-85099 and EMD-85100 for MPER-rich, t1k1, t2k5, t2k7, t3, and the corresponding coordinates in the Protein Data Bank under 48BZ, 48DN, 48DP, 48DQ and 48DR. HR1_N_-focused CryoSieve maps and amplified MPER-rich nanodisc density are also included in EMDB as additional maps. Reference structures used in the clustering analysis are listed above with their PDB identifiers.

## Code Availability

No custom scripts were utilized in this research.

## Acknowledgements

This study was supported by the National Key Research and Development Program of China (2023YFF1204400 and 2023YFF1204401), the National Natural Science Foundation of China (12125401), the National Institutes of Health of the United States (AI145547), by the Michael Siff Fund for Basic Research and by a gift from the late William F. McCarty-Cooper. The research was also supported by the Center of Life Science at Peking University and the Basic Research Core of the University of Alabama, Birmingham Center for AIDS Research (NIH grant AI027767). Cryo-EM data were collected at the Harvard Cryo-EM Center for Structural Biology at Harvard Medical School. The data processing was performed in part in the Weiming No. 1 and Life Science No. 1 High-Performance Computing Platform at Peking University.

## Author Contributions

Q.W., S.Z., J.S. and Y.M. conceived this study. Z.Z., S.A. and J.S. designed and characterized the phenotypes of the TFAR Env. H. Ding and J.C.K. generated the TFAR Env-expressing cells. S.Z. established a purification scheme for the TFAR Envs and prepared Env trimers. S.Z. analyzed cleavage, trimerization and Env antigenicity. E.P.G. and H. Desaire analyzed the glycosylation of the purified TFAR Env. S.Z. screened the samples for optimal cryo-EM imaging. S.Z. and Q.W. collected and pre-processed the cryo-EM data. Q.W. analyzed the cryo-EM data, refined the maps, and built the structural models. Q.W., S.Z., Z.Q., W.M., J.S. and Y.M. analyzed and interpreted the Env structural models. Q.W., S.Z., Y.M. and J.S. wrote the manuscript with input from the other authors.

## Supplemental Figures and Legends

**Supplemental Figure S1.**
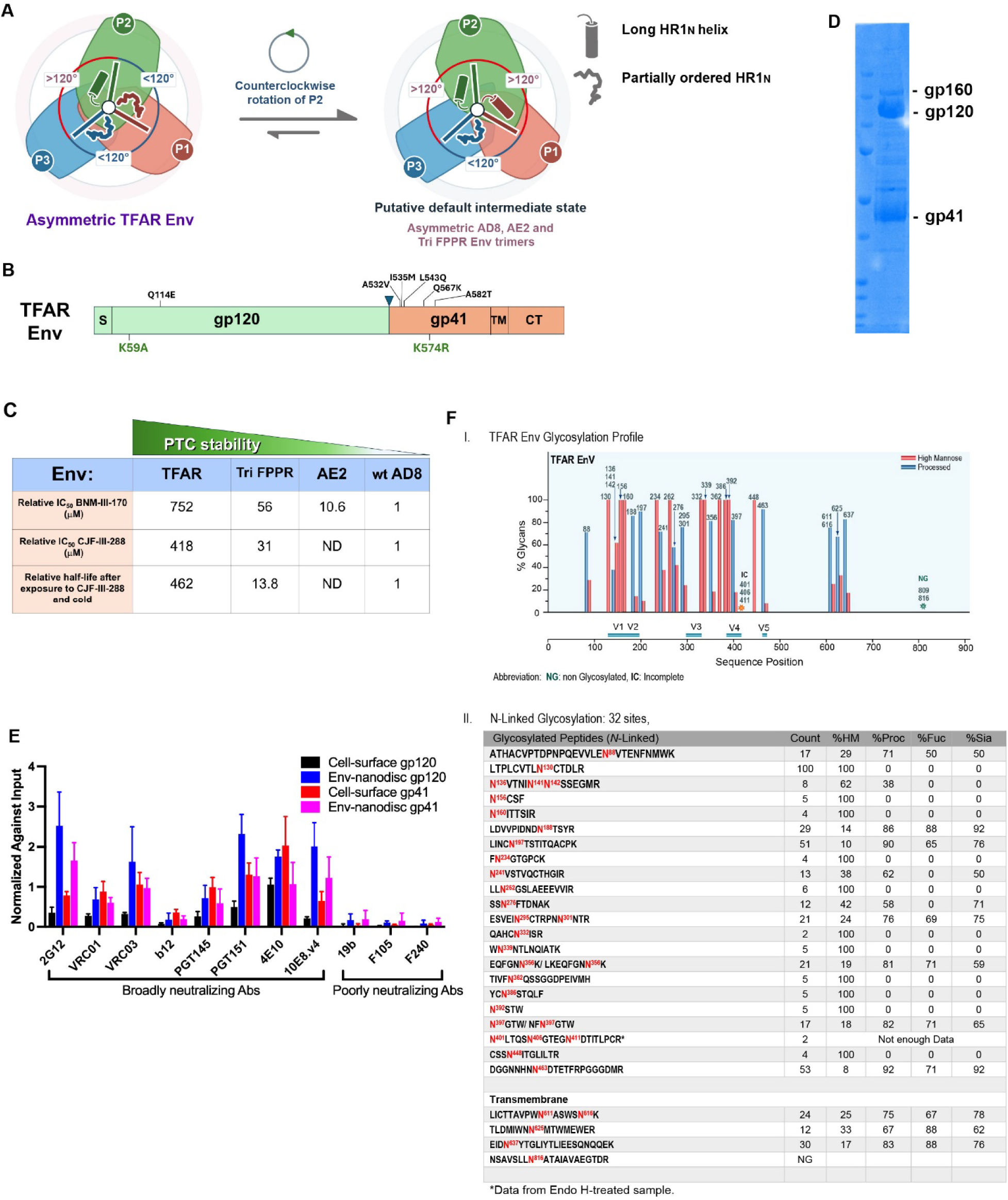
Characterization of the PTC-stabilized HIV-1 TFAR Env. **(A)** The TFAR Env trimer differs from previously characterized AD8, AE2 and Tri FPPR Envs, which have been suggested to represent the Default Intermediate State (DIS)^35,36^. The wild-type HIV-1 AD8 Env trimers and the moderately PTC-stabilized derivatives, AE2 and Tri FPPR Envs, are asymmetric, exhibiting two large and one small interprotomer interfaces. In the large interprotomer interfaces, the gp41 HR1_N_ regions are long α-helices, whereas in the small interface between Protomers 3 and 1 (P3-P1), the HR1_N_ region is a partially ordered coil. The TFAR Env trimers are also asymmetric but have only one large interprotomer interface (P2-P3) and two small interprotomer interfaces (P3-P1 and P1-P2). Only the gp41 HR1_N_ region in the large P2-P3 interprotomer interface is helical, whereas the other two HR1_N_ regions are partially ordered coils. A counterclockwise rotation of the TFAR Env Protomer 2 (when viewed from the viral membrane) could reproduce the asymmetry observed for the AD8, AE2 and Tri FPPR Env trimers. **(B)** A schematic diagram of the HIV-1 TFAR Env shows the gp120 and gp41 subunits (S-signal peptide; TM-gp41 transmembrane region; CT-gp41 cytoplasmic tail). In addition to the six PTC-stabilizing changes in Tri FPPR Env (labeled above the diagram), TFAR Env has two PTC-stabilizing changes (K59A and K574R)^19^ (labeled below the diagram). **(C)** The sensitivity of recombinant viruses pseudotyped with the indicated Envs to CD4-mimetic compounds (BNM-III-170 and CJF-III-288) and exposure to cold (0°C) is shown, relative to the parental wild-type (wt) HIV-1 AD8. The pseudoviruses with TFAR Env are 13-33-fold more resistant to CD4-mimetic compounds and cold than pseudoviruses with Tri FPPR Env. **(D)** Coomassie Brilliant Blue stain of a gel showing the TFAR Env purified in sulfo-cubipol nanodiscs. After counterselection with a combination of pNAbs, more than 95% of the TFAR Env is cleaved. **(E)** The antigenicity of the purified TFAR Env in sulfo-cubipol nanodiscs was evaluated by precipitation with a panel of bNAbs and pNAbs. In parallel, the same panel of bNAbs and pNAbs was used to precipitate Env from the surface of A549-TFAR cells. The amounts of gp120 and gp41 precipitated from the Env-nanodisc preparation and the cell surface were normalized to the level of each Env glycoprotein in the input samples. **(F)** The glycosylation profile of the purified TFAR Env was determined by mass spectrometry^35^. Note that all three potential N-linked glycosylation sites (Asn 130, Asn 156 and Asn 160) at the apex of the TFAR Env trimer are modified by high-mannose glycans, consistent with the tight packing of this region in the TFAR Env structures.

**Supplemental Figure S2.**
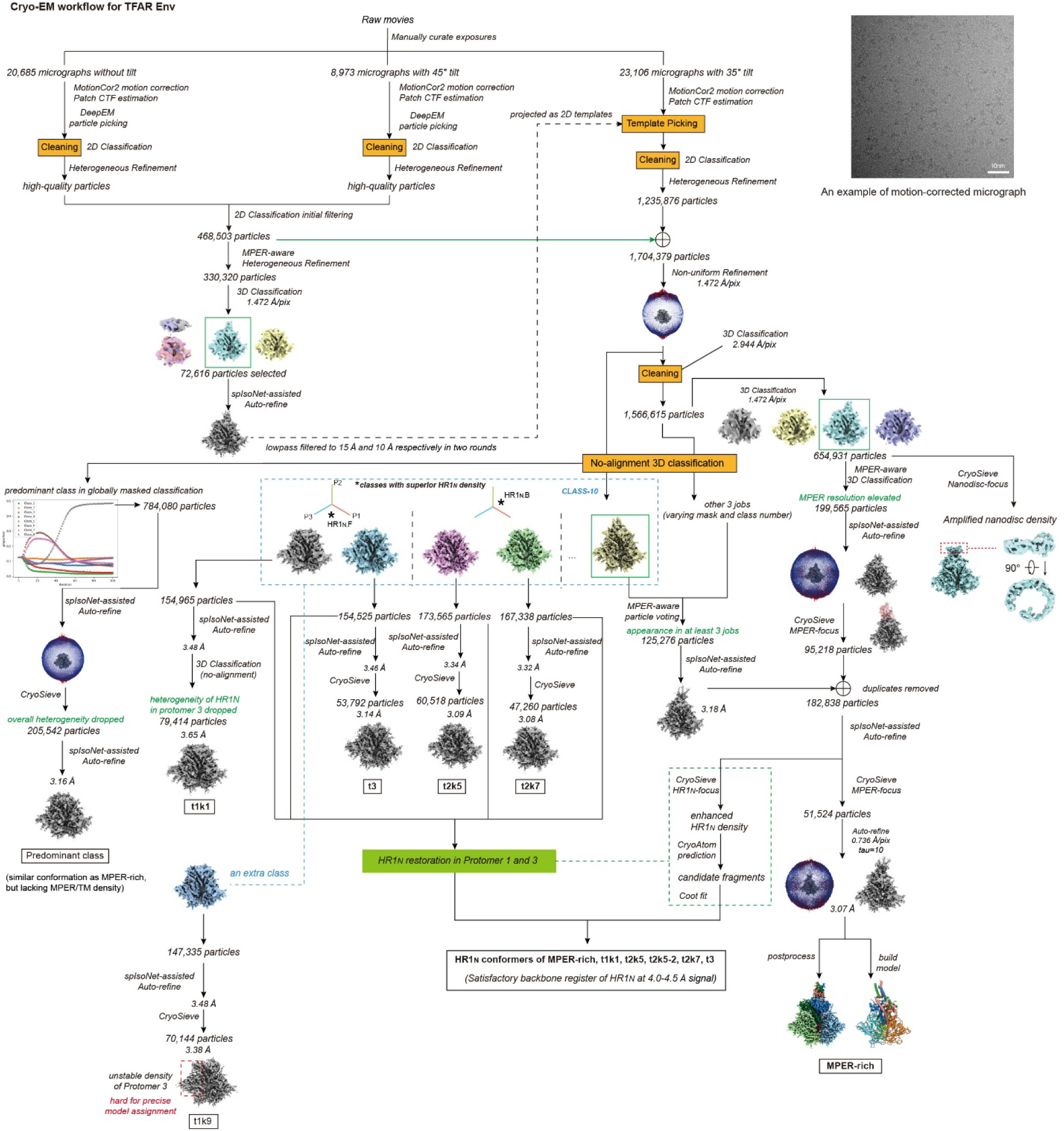
Cryo-EM processing and model-building workflow for TFAR Env conformational classes. For cryo-EM processing of the TFAR Env, 20,685 untilted, 8,973 45°-tilted and 23,106 35°-tilted micrographs were motion-corrected and subjected to CTF estimation, particle picking and iterative two- and three-dimensional classification^56–62^. The combined set of 1,704,379 particles was separated through global and focused classification branches. spIsoNet-assisted refinement^42^ and CryoSieve selection^43^ yielded the MPER-rich map of high resolution. The t1k1, t2k5, t2k7 and t3 classes were selected based on the outstanding density of the HR1_N_ regions of Protomer 1 or Protomer 3 and refined with the same methods. Additional classes include a t2k5-2 alternative class featuring a minor HR1_N_.B conformation in t2k5, a t1k9 class and a predominant ectodomain class^42,43^. Focused CryoSieve maps^43^ guided HR1_N_ reconstruction and CryoAtom-assisted model building^63^. Particle numbers, sampling, masks and nominal resolutions are indicated at each step. A representative motion-corrected micrograph is shown at upper right (scale bar, 10 nm).

**Supplemental Figure S3.**
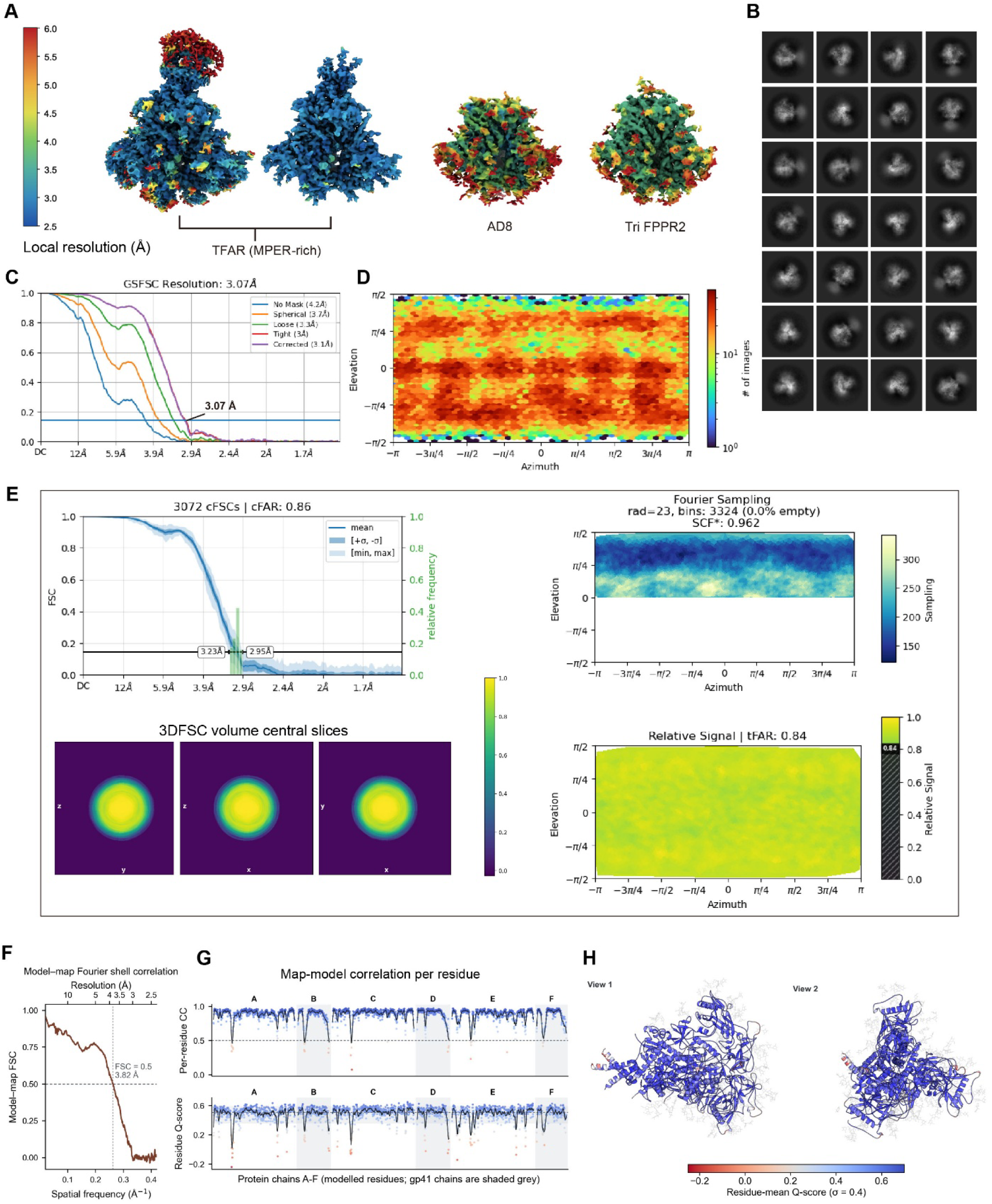
Cryo-EM reconstruction and model validation of the MPER-rich TFAR Env. **(A)** Local-resolution maps of the MPER-rich TFAR reconstruction (the same view at different contour levels) and the previously reported AD8 and Tri FPPR2 Env reconstructions^35,36^, colored according to the 2.5–6.0 Å scale at left. **(B)** Representative 2D class averages from the final MPER-rich TFAR set of 51,524 particles. **(C)** Gold-standard Fourier shell correlation (GSFSC) curves calculated with the indicated masks; the 0.143 criterion indicates an overall resolution of 3.07 Å. **(D)** Viewing-direction distribution of particles in the final reconstruction. **(E)** CryoSPARC v5.0.6 Orientation Diagnostics^58^. The 3,072 conical FSC curves give a conical FSC area ratio (cFAR) of 0.86 and directional 0.143 crossings of 2.95–3.23 Å; central slices through the 3DFSC volume are shown^70^. Fourier-space sampling yields an SCF* value of 0.962^71,72^. The Relative Signal by viewing direction and a toroidal FSC area ratio (tFAR) of 0.84 are reported. **(F)** Model–map FSC, with FSC = 0.5 at 3.82 Å. **(G)** Per-residue model–map correlation coefficient and Q-score profiles across modeled chains A–F. **(H)** Two views of the MPER-rich TFAR atomic model are shown, colored by residue-mean Q-score (σ = 0.4).

**Supplemental Figure S4.**
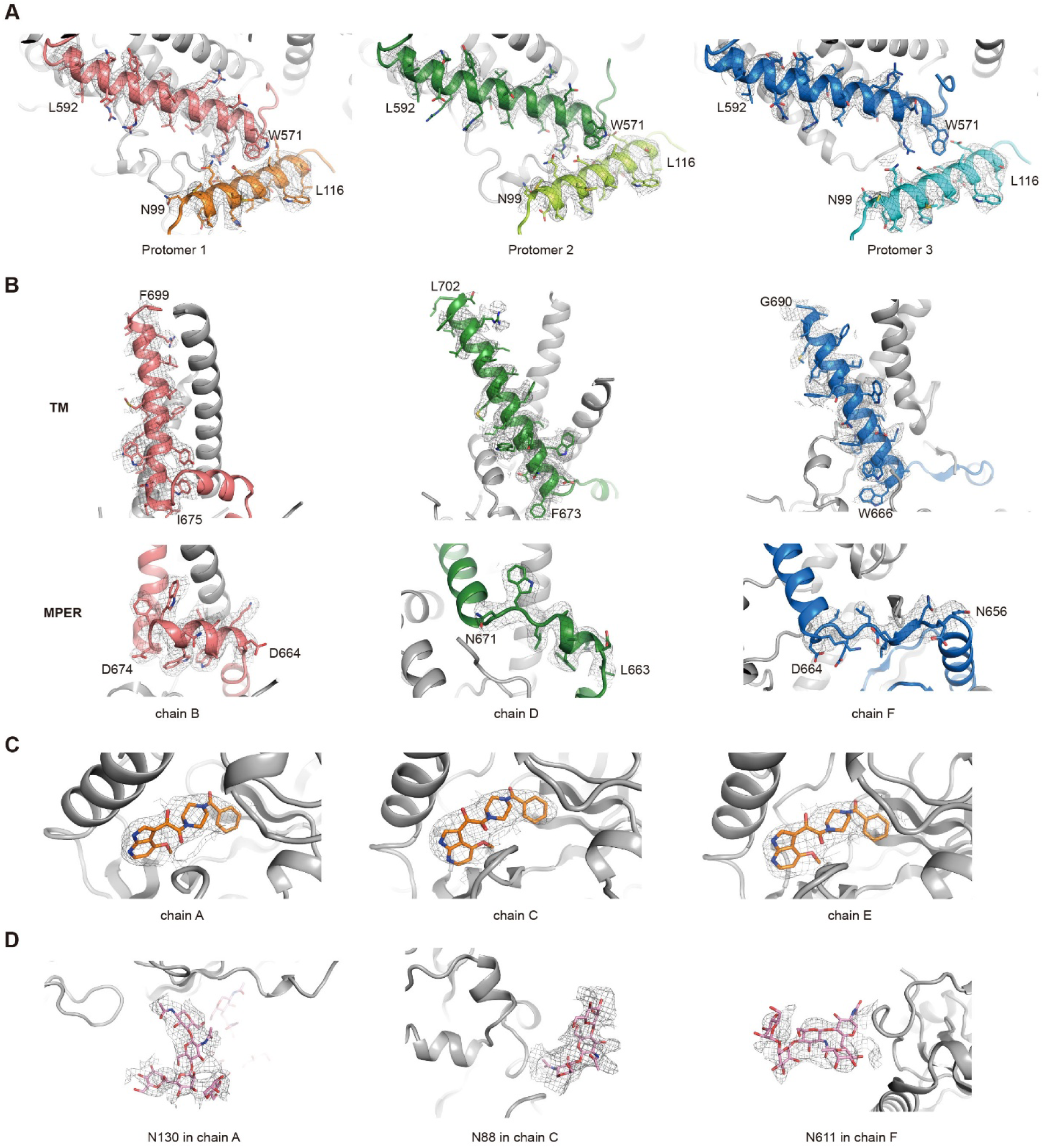
Cryo-EM map density support for the MPER-rich TFAR Env atomic model, BMS-806 and representative glycans. **(A)** Map–model views of the gp120 α1–gp41 HR1_C_ interface in Protomers 1, 2 and 3. The map density supports the modeled helices spanning gp120 residues Asn 99–Leu 116 and gp41 residues Trp 571–Leu 592, two regions that include Asp 107 and Arg 574, which form a PTC-stabilizing bond in the TFAR Env^19^. **(B)** Density for the TM (top) and MPER (bottom) regions of gp41 chains B, D and F. The N- and C-terminal residues of the modeled segments are labeled. The map density supports the protomer-specific TM and MPER conformations in the model. **(C)** BMS-806 fitted into its density in gp120 chains A, C and E, demonstrating ligand occupancy in all three protomers. **(D)** Representative N-linked glycan density at Asn 130 in chain A, Asn 88 in chain C and Asn 611 in chain F.

**Supplemental Figure S5.**
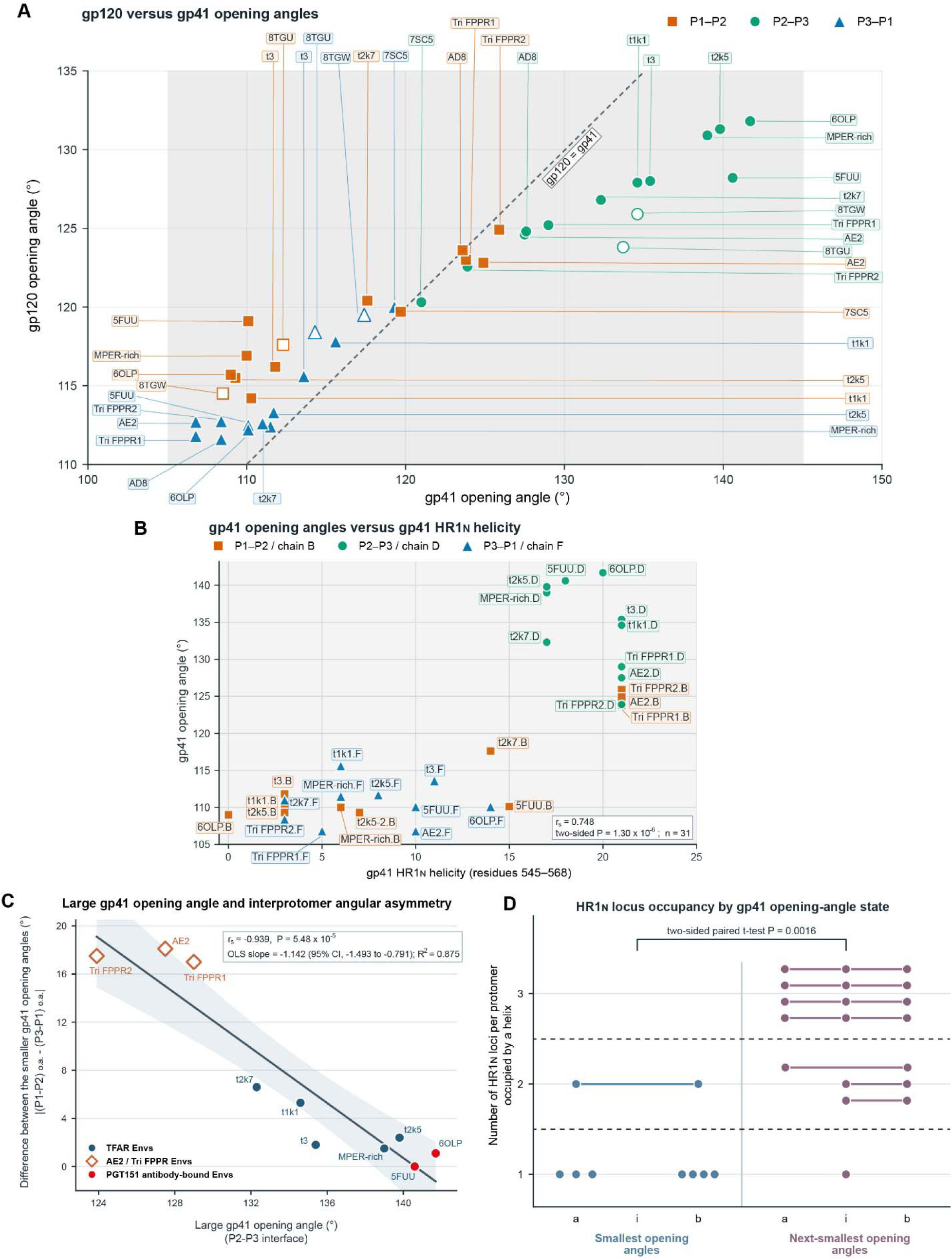
Env interprotomer opening angles and gp41 HR1_N_ conformation. **(A)** The opening angles between the gp120 and gp41 subunits were compared for the three interprotomer interfaces in each of 12 membrane Env models (36 angle pairs). The interprotomer opening angles were measured as described in Methods. Squares, circles and triangles denote the P1–P2, P2–P3 and P3–P1 interfaces, respectively. Labels identify the source model. Note that C3 symmetry was imposed during the reconstruction of a membrane-anchored SOSIP Env (7SC5)^78^. We also include two cryo-EM structures (8TGU and 8TGW) of unliganded soluble gp140 SOSIP.664 Env trimers that were reconstructed without imposing C3 symmetry (open symbols)^79^; compared with the membrane Envs, these soluble trimers exhibit smaller gp120 opening angles in the P2-P3 interface. The dashed line indicates equal gp120 and gp41 opening angles. **(B)** Relationship between the interprotomer gp41 opening angle and the helicity of the HR1_N_ region associated with the interprotomer interface. Each point represents one modeled interface and is labeled by structure and chain; symbols distinguish the P3–P1/chain F, P1–P2/chain B and P2–P3/chain D interfaces. HR1_N_ helicity correlates with gp41 opening angle (Spearman r_S_ = 0.748, two-sided P = 1 × 10LJLJ). **(C)** The figure shows the relationship between the opening angle of the large gp41 interprotomer (P2-P3) interface and the absolute value of the difference between the P1-P2 and P3-P1 opening angles (Spearman r_S_ = -0.939, two-sided P=5.48 x 10^-5^). **(D)** The relationship between helix occupancy in the structural HR1_N_ loci and the interprotomer interfaces with the smallest and next-smallest gp41 opening angles is shown. Loci a, i and b correspond to residues 548–552, 553–557 and 558–566, respectively. The next-smallest-angle protomers typically have helices occupying more HR1_N_ loci than their paired smallest-angle protomers (two-sided P = 0.0016).

**Supplemental Figure S6.**
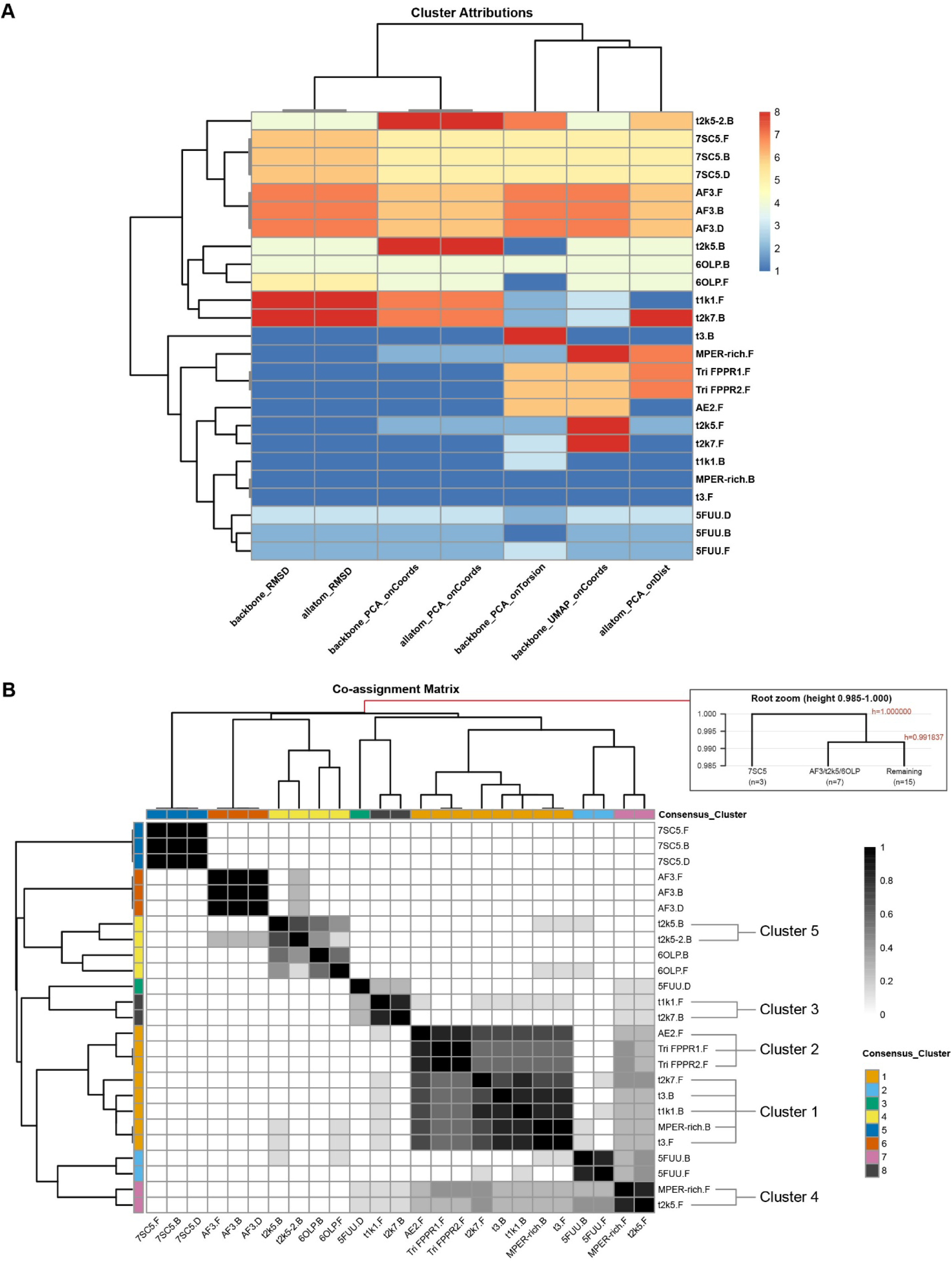
Consensus clustering of gp41 HR1_N_ conformers. **(A)** Cluster assignments for 25 gp41 chains across the seven unsupervised structural analyses described in Methods^51,74–77^. Rows are individual chains, columns are analysis variants and colors denote the assigned cluster label (1–8); dendrograms provide display ordering based on the cluster-label matrix; numeric distances between nominal cluster IDs do not necessarily correspond to structural distances. **(B)** Co-assignment matrix showing, for every pair of chains, the fraction of analyses in which the pair received the same cluster assignment (white, 0; black, 1)^77^; the consensus clustering and its cut-off are defined in Methods. The eight consensus clusters are color-coded along the matrix margins, and brackets on the right identify the five clusters analysed in the main text. The inset enlarges the root of the dendrogram separating the 7SC5, AF3/t2k5/6OLP and remaining groups.

**Supplemental Figure S7.**
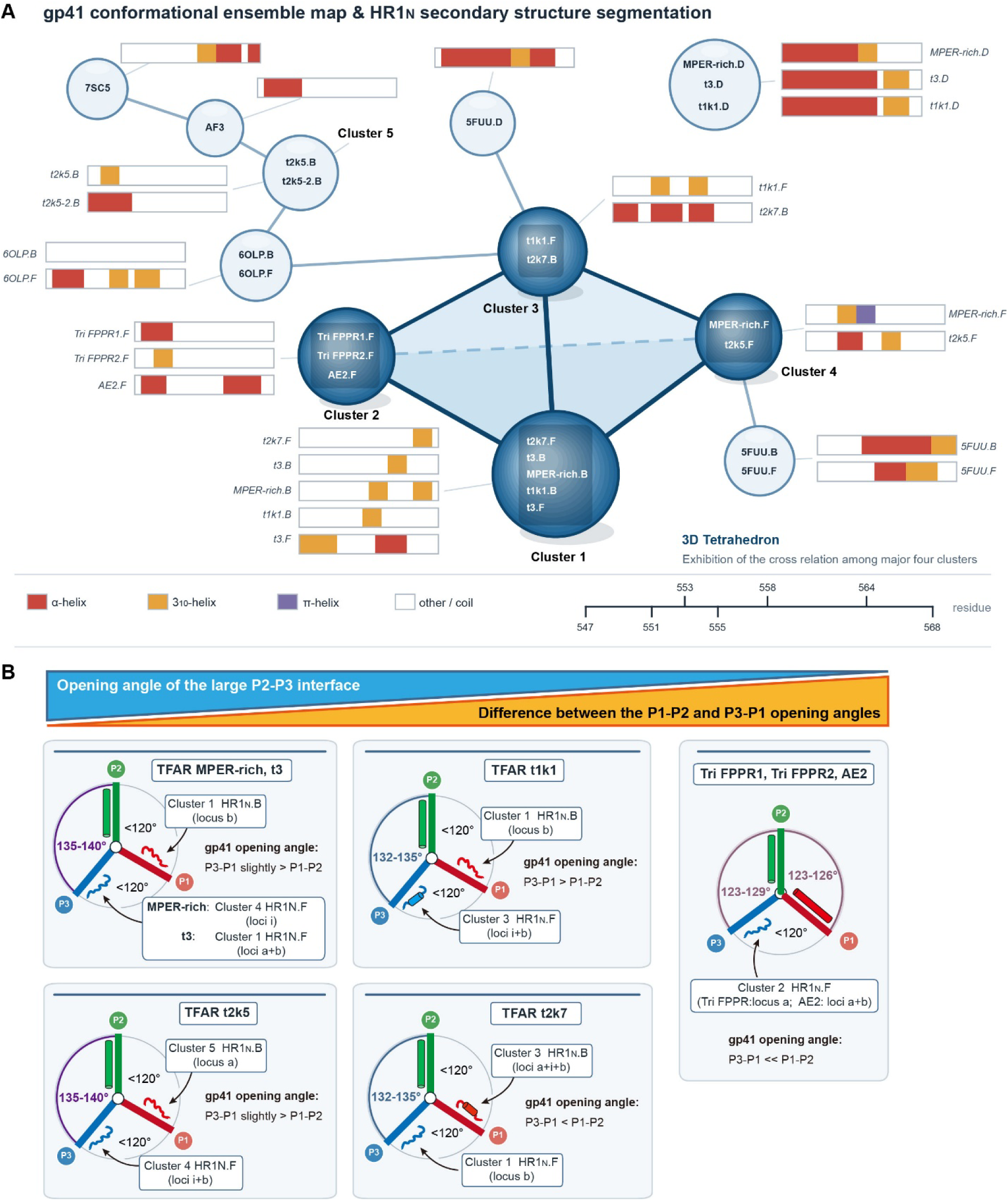
Clustering, secondary structures and distribution of gp41 HR1_N_ conformers in membrane HIV-1 Env models. **(A)** EnsembleFlex-derived conformational map of experimental and reference gp41 structures, labeled by model and chain; the hierarchical clustering is shown in Figure S6^51^. Dark blue spheres comprise four closely related HR1_N_ conformational clusters derived from the TFAR, Tri FPPR and AE2 Env analyses; pale blue spheres contain TFAR Cluster 5 as well as more distant reference conformers, including 7SC5^78^, the AlphaFold 3 model (AF3)^50^, 5FUU^32^ and 6OLP^27^. Bars adjacent to each sphere show secondary-structure assignments for HR1_N_ residues 547–568 (red, α-helix; orange, 3_10_-helix; blue, π-helix; white, coil or other). The conformational ensemble illustrates structural similarity and does not imply temporal trajectories. **(B)** The relationship between gp41 HR1_N_ structures and the interprotomer opening angles of the indicated Envs is shown schematically, with the Env protomers colored as in the Figure 1A legend and the HR1_N_ regions depicted as helices, partially ordered coils or helix-coil combinations. Proceeding from left to right in the image, the opening angle of the large P2-P3 interface decreases and the absolute value of the difference between the P1-P2 and P3-P1 opening angles increases; the negative correlation between these variables is shown in Figure S5C. For each Env, the helicity, presence of helical structures in HR1_N_ loci a, i and b, and the relationship between the opening angles of the P1-P2 and P3-P1 interfaces are shown. Note that in the smallest interprotomer interfaces, HR1_N_ regions exhibit low helicity and often have a single helix at locus a or locus b.

**Supplemental Figure S8.**
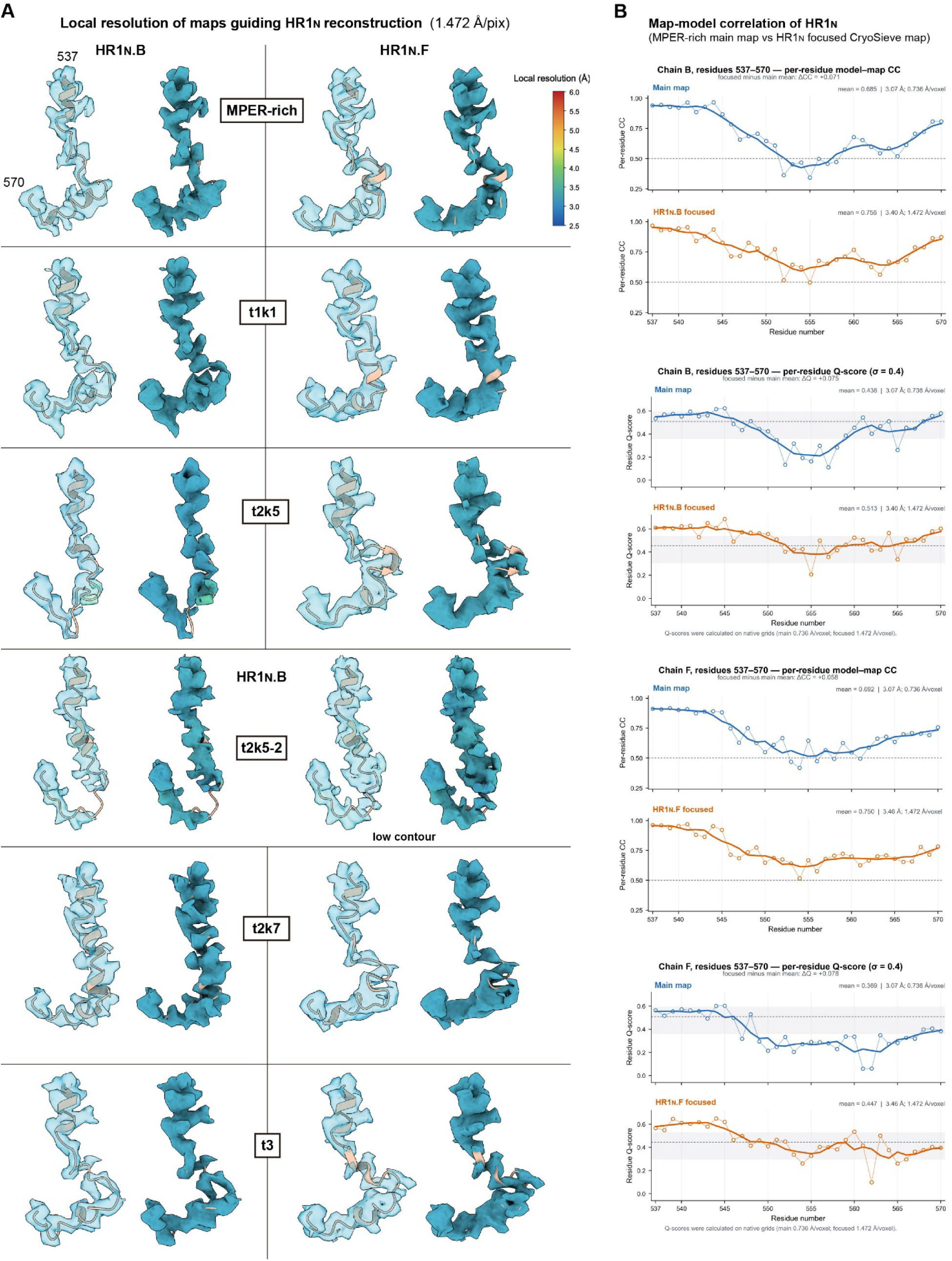
Focused-map support for reconstruction of heterogeneous HR1_N_ conformers. **(A)** Map–model views and local-resolution coloring for HR1_N_ in chains B and F from the MPER-rich, t1k1, t2k5, alternative t2k5-2, t2k7 and t3 classes. Focused maps were sampled at 1.472 Å per pixel. The alternative t2k5-2 HR1N.F map is shown after lowpass filtering to 5 Å. The models are backbone-guided; sidechain positions in the most heterogeneous regions should be interpreted cautiously. **(B)** Per-residue model–map correlation coefficient and Q-score (σ = 0.4) for MPER-rich TFAR HR1_N_ residues 537–570 in chains B and F, comparing the main reconstruction (blue) with HR1_N_-focused CryoSieve maps (orange). Focused selection increases the mean chain-B CC from 0.685 to 0.756 and Q-score from 0.438 to 0.513, and the mean chain-F CC from 0.692 to 0.750 and Q-score from 0.369 to 0.447. Sampling values are indicated in the plots.

**Supplemental Figure S9.**
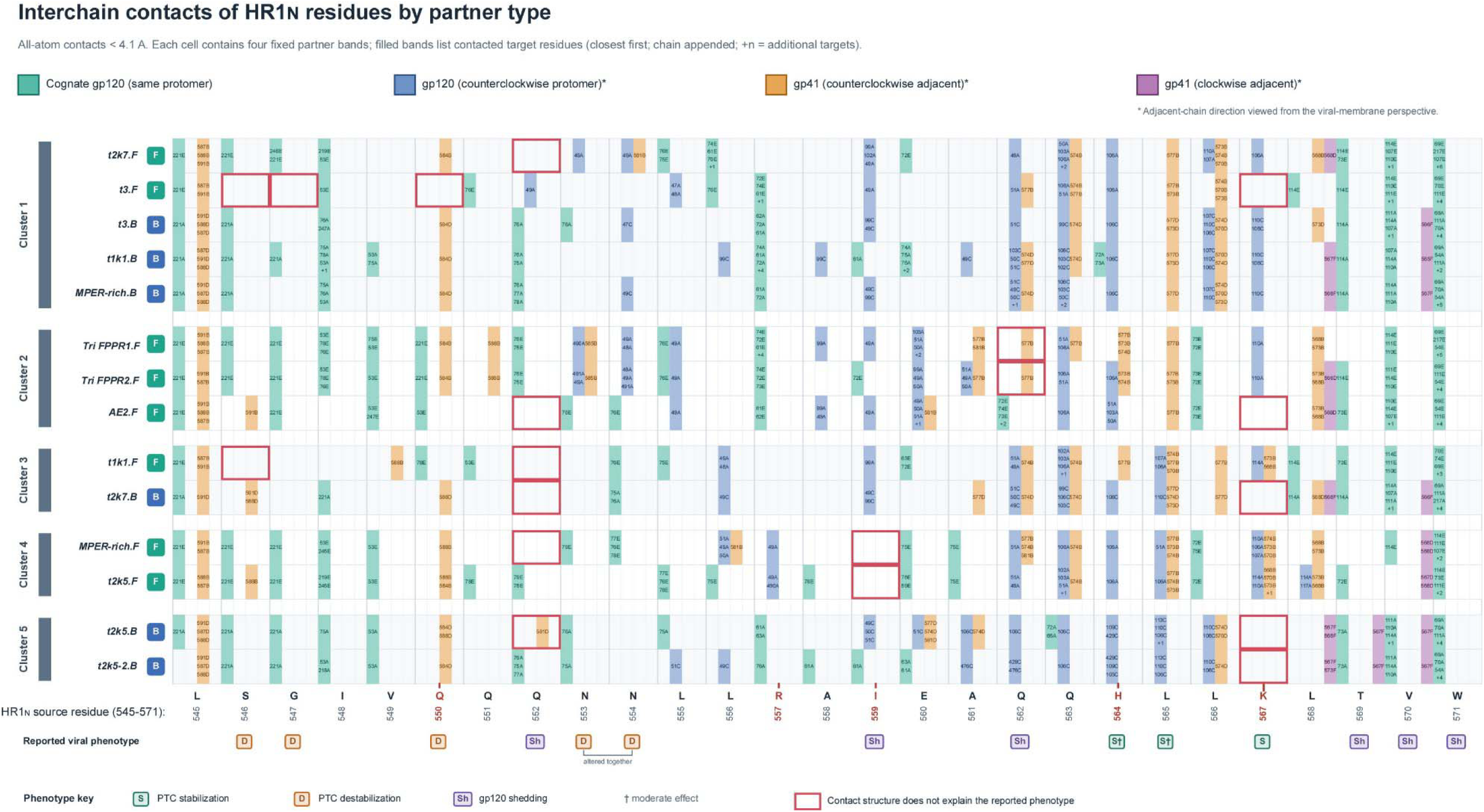
Interchain contact landscapes of HR1_N_ conformers and their relationship to reported viral phenotypes. We show all-atom contacts shorter than 4.1 Å made by HR1_N_ source residues 545–571 in the indicated TFAR, Tri FPPR and AE2 conformers, grouped by conformational cluster. The matrix cell for each HR1_N_ source residue contains four fixed partner bands: cognate gp120 (green), gp120 on the counterclockwise-adjacent protomer (blue), gp41 on the counterclockwise-adjacent protomer (orange) and gp41 on the clockwise-adjacent protomer (purple) (directionality based on viewing the Env trimer from the viral membrane). Filled bands list contacted target residues (closest first, with chain identifier; +n indicates additional targets). Reported phenotypes resulting from substitutions at the source residue are indicated below the matrix: S, PTC stabilization; D, PTC destabilization; Sh, gp120 shedding; dagger, moderate effect^19,47–49^. Red outlines mark cases in which the displayed contact structure does not explain the reported phenotype.

**Supplemental Figure S10.**
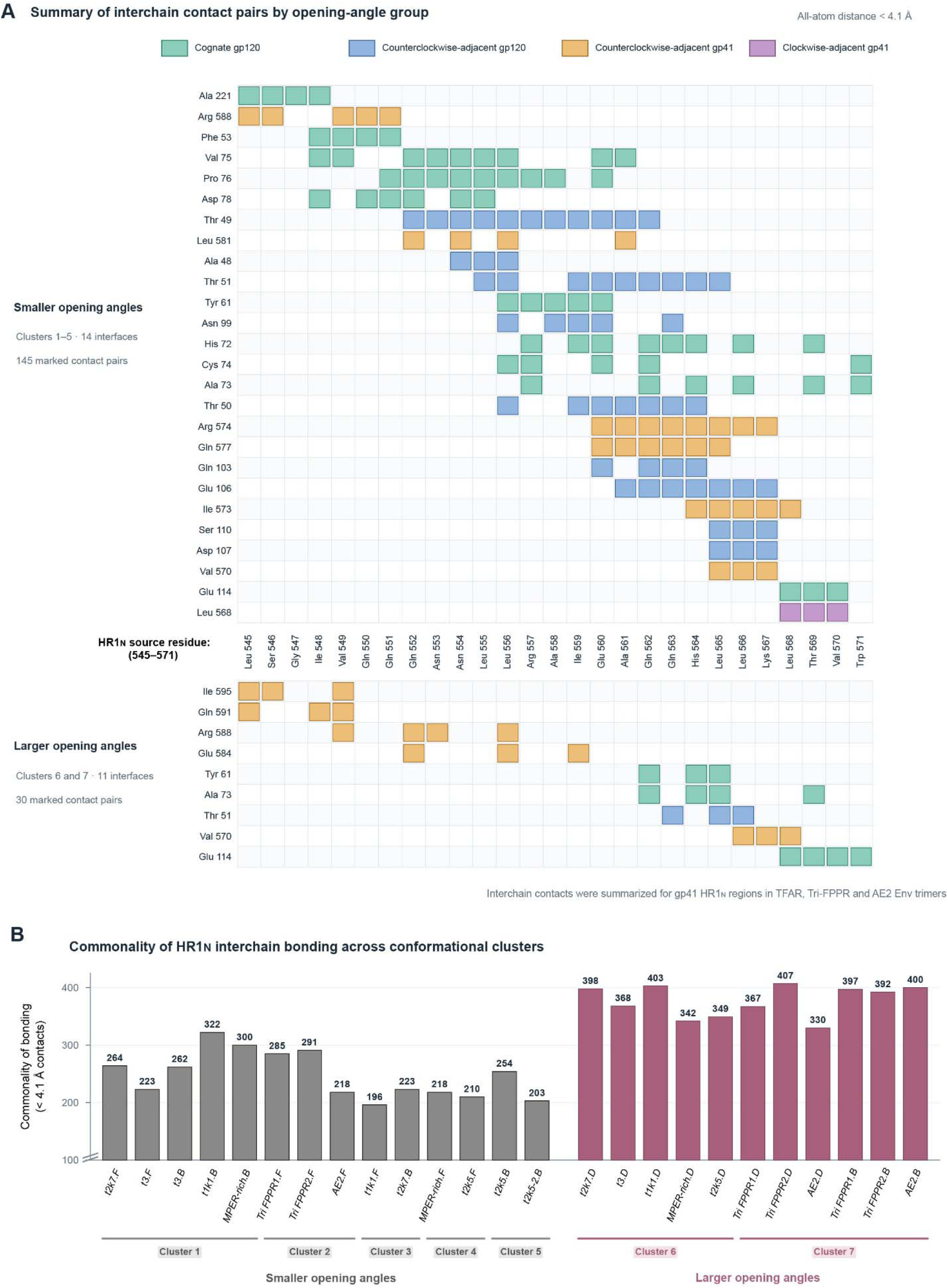
HR1_N_ contact networks and contact commonality in the large and small interprotomer interfaces. **(A)** Summary of high-frequency interchain contact pairs involving HR1_N_ residues 545–571 in TFAR, Tri FPPR and AE2 Env trimers, using an all-atom distance cutoff of 4.1 Å. Columns are HR1_N_ source residues and rows are contacted target residues; colors identify cognate gp120, counterclockwise-adjacent gp120, counterclockwise-adjacent gp41 and clockwise-adjacent gp41 partners (directionality based on viewing the Env trimer from the viral membrane). Interprotomer interfaces with smaller opening angles (Clusters 1–5; 14 interfaces) contain 145 marked contact pairs, whereas interfaces with larger opening angles (Clusters 6–7; 11 interfaces) contain 30. **(B)** Model-wise commonality scores for HR1_N_ interchain bonding are reported, grouped by conformational cluster and small/large opening angles. Values are printed above the bars. The commonality scores for the small and large interprotomer interfaces were normalized to account for the differences in the number of Env classes/chains in the groups (14 and 11, respectively).

**Table S1.** Cryo-EM data collection, refinement, and validation statistics.

|  | **MPER-rich** | **t1k1** | **t2k5** | **t2k7** | **t3** |
|---|---|---|---|---|---|
| **Data collection and processing** |  |  |  |  |  |
| Magnification | 105,000 | 105,000 | 105,000 | 105,000 | 105,000 |
| Voltage (kV) | 300 | 300 | 300 | 300 | 300 |
| Electron exposure (e/Å<sup>2</sup>)† | 50.0–64.3 | 50.0–64.3 | 50.0–64.3 | 50.0–64.3 | 50.0–64.3 |
| Defocus range (µm) | −0.8 to −2.5 | −0.8 to −2.5 | −0.8 to −2.5 | −0.8 to −2.5 | −0.8 to −2.5 |
| Pixel size (Å)‡ | 0.736 | 0.736 | 0.736 | 0.736 | 0.736 |
| Symmetry imposed | C1 | C1 | C1 | C1 | C1 |
| Initial particles (no.) | 1,704,379 | 1,704,379 | 1,704,379 | 1,704,379 | 1,704,379 |
| Final particles (no.) | 51,524 | 79,414 | 60,518 | 47,260 | 53,792 |
| Map resolution (Å) | 3.1 | 3.7 | 3.1 | 3.1 | 3.1 |
| FSC threshold | 0.143 | 0.143 | 0.143 | 0.143 | 0.143 |
| Map resolution range (Å)¶ | 2.2–6.5 | — | — | — | — |
| **Refinement** |  |  |  |  |  |
| Model resolution (Å)§ | 3.2 | 3.7 | 3.4 | 3.5 | 3.2 |
| FSC threshold | 0.143 | 0.143 | 0.143 | 0.143 | 0.143 |
| Map-sharpening B factor (Å<sup>2</sup>) | 0.0 | 0.0 | 0.0 | 0.0 | 0.0 |
| **Model composition** |  |  |  |  |  |
| Non-hydrogen atoms | 18,886 | 14,761 | 14,740 | 14,712 | 14,771 |
| Protein residues | 1,971 | 1,863 | 1,863 | 1,857 | 1,865 |
| Ligands | 246 | 0 | 0 | 0 | 0 |
| **B factors (Å<sup>2</sup>)** |  |  |  |  |  |
| Protein | 112.32 | 97.94 | 105.13 | 112.84 | 108.21 |
| Ligands | 143.47 | — | — | — | — |
| **R.m.s. deviations** |  |  |  |  |  |
| Bond lengths (Å) | 0.017 | 0.007 | 0.007 | 0.006 | 0.005 |
| Bond angles (degree) | 1.885 | 0.996 | 1.041 | 1.061 | 0.966 |
| **Validation** |  |  |  |  |  |
| MolProbity score | 2.50 | 2.18 | 2.47 | 2.29 | 1.96 |
| Clashscore | 9.72 | 8.30 | 9.27 | 8.47 | 6.11 |
| Poor rotamers (%) | 4.68 | 2.66 | 4.53 | 3.39 | 2.17 |
| **Ramachandran plot** |  |  |  |  |  |
| Favored (%) | 92.27 | 93.88 | 92.32 | 93.43 | 94.66 |
| Allowed (%) | 6.86 | 5.25 | 5.52 | 4.83 | 4.43 |
| Disallowed (%) | 0.87 | 0.87 | 2.16 | 1.74 | 0.92 |

**†** The data from three acquisition batches were combined; recorded total doses span 50.015–64.305 e/Å<sup>2</sup>.
**‡** Acquisition pixel size. Reconstruction sampling: 0.736 Å/voxel (MPER-rich); 1.472 Å/voxel (other maps).
**§** Unmasked map–model FSC = 0.143 from Phenix 2.1 mtriage; exact values and provenance are in the notes.
**¶** CryoSPARC local FSC = 0.143; mask-internal 1st–99th percentiles. Because the maps of t1k1, t2k5, t2k7, t3 TFAR classes were reconstructed at 1.472 Å/voxel, the resolution range is omitted for these columns due to the Nyquist limit.

**Table S2.**
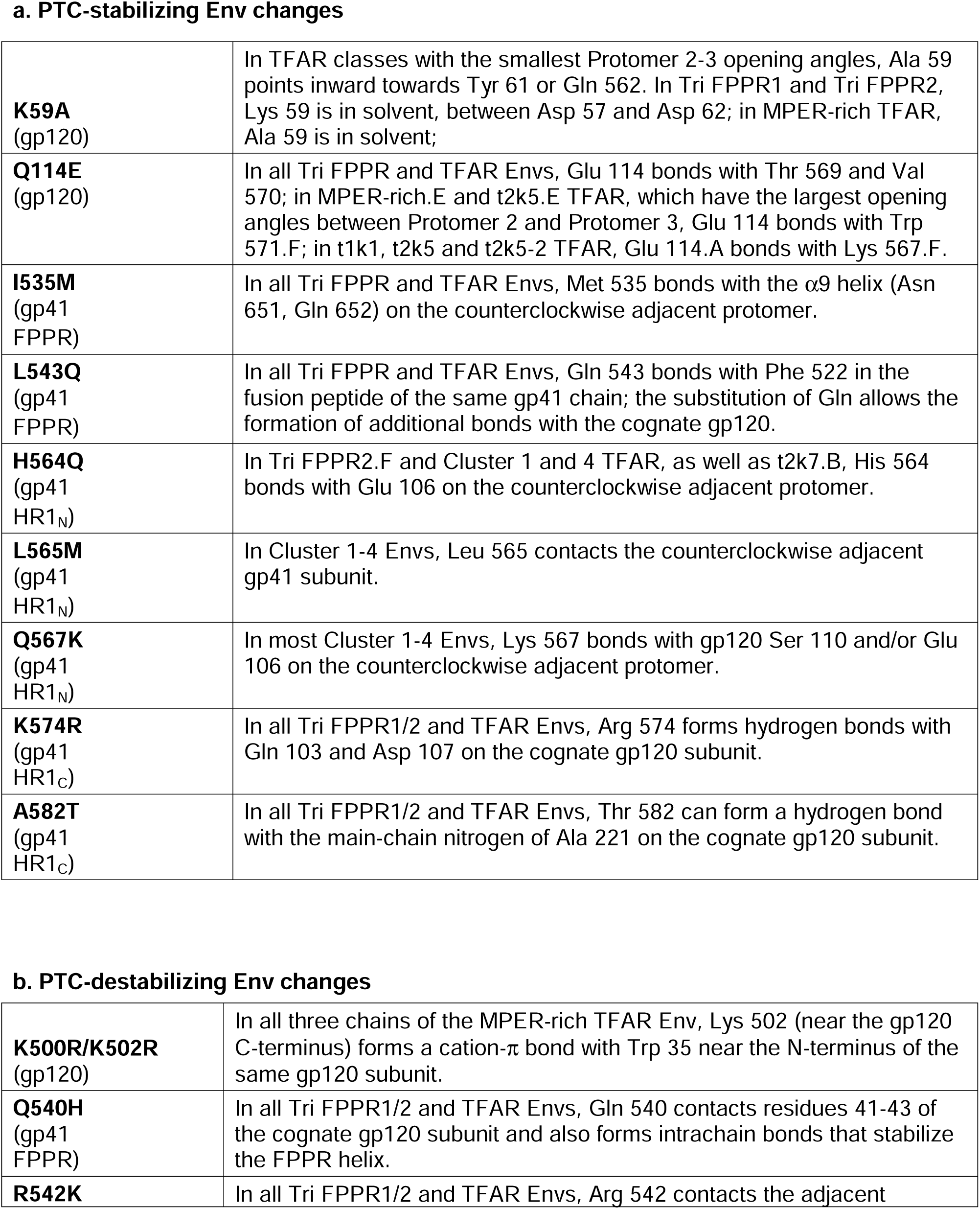
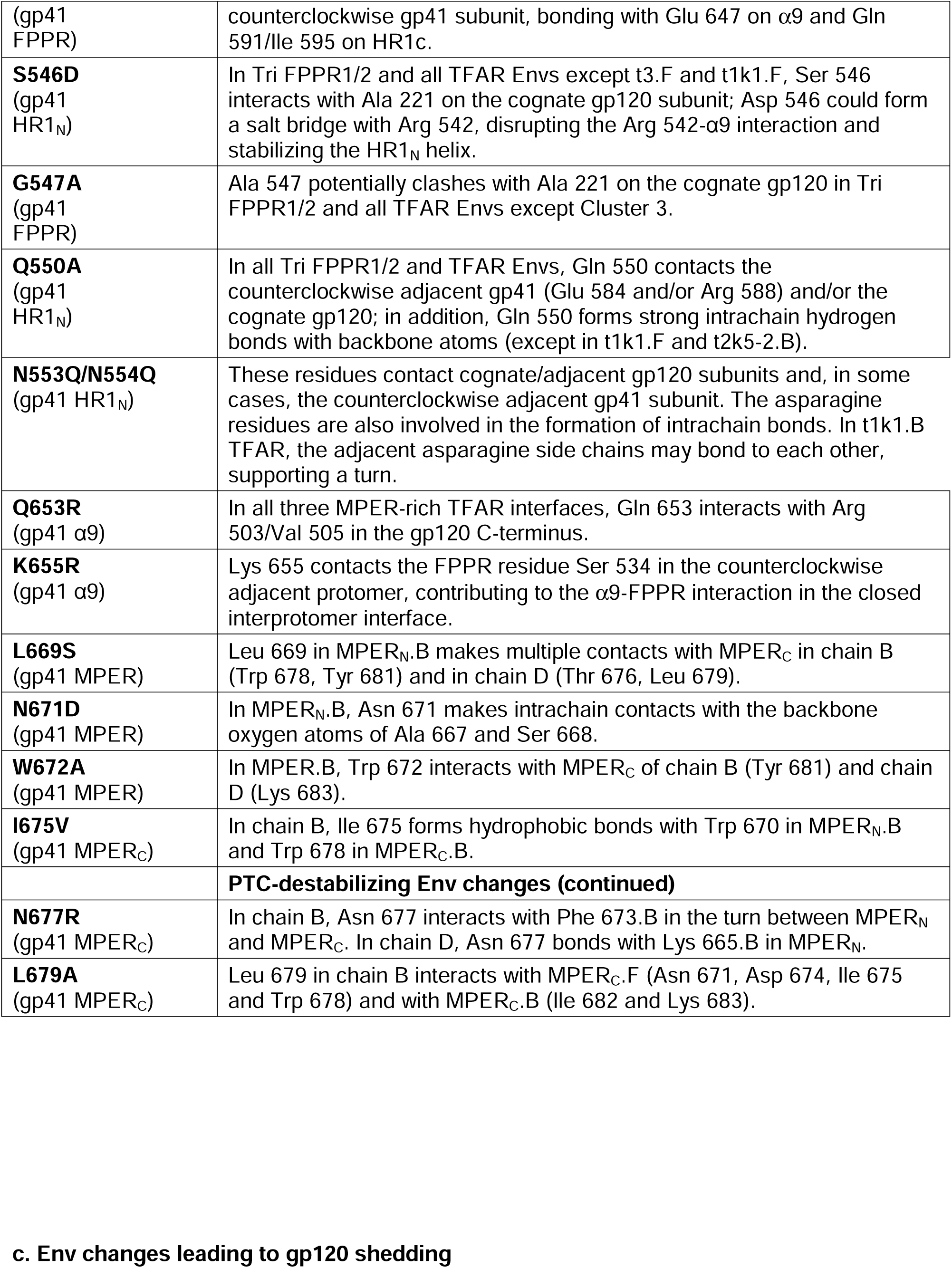
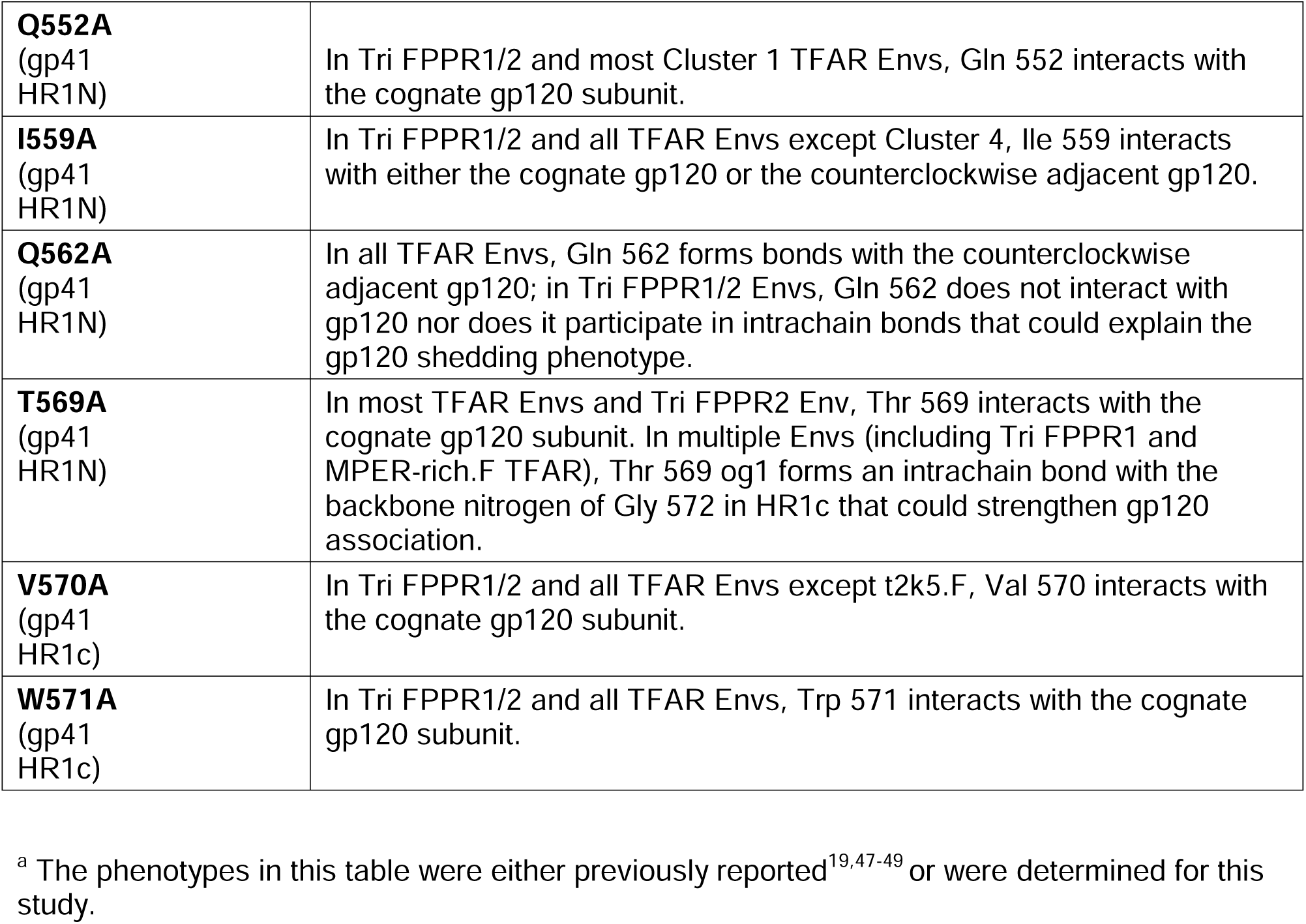
Explanation of Env mutant phenotypes by the TFAR and Tri FPPR Env structures in the smaller interprotomer interfaces^a^.

| **a. PTC-stabilizing Env changes** |  |
|---|---|
| **K59A**<br>(gp120) | In TFAR classes with the smallest Protomer 2-3 opening angles, Ala 59 points inward towards Tyr 61 or Gln 562. In Tri FPPR1 and Tri FPPR2, Lys 59 is in solvent, between Asp 57 and Asp 62; in MPER-rich TFAR, Ala 59 is in solvent; |
| **Q114E**<br>(gp120) | In all Tri FPPR and TFAR Envs, Glu 114 bonds with Thr 569 and Val 570; in MPER-rich.E and t2k5.E TFAR, which have the largest opening angles between Protomer 2 and Protomer 3, Glu 114 bonds with Trp 571.F; in t1k1, t2k5 and t2k5-2 TFAR, Glu 114.A bonds with Lys 567.F. |
| **I535M**<br>(gp41<br>FPPR) | In all Tri FPPR and TFAR Envs, Met 535 bonds with the α9 helix (Asn 651, Gln 652) on the counterclockwise adjacent protomer. |
| **L543Q**<br>(gp41<br>FPPR) | In all Tri FPPR and TFAR Envs, Gln 543 bonds with Phe 522 in the fusion peptide of the same gp41 chain; the substitution of Gln allows the formation of additional bonds with the cognate gp120. |
| **H564Q**<br>(gp41<br>HR1<sub>N</sub>) | In Tri FPPR2.F and Cluster 1 and 4 TFAR, as well as t2k7.B, His 564 bonds with Glu 106 on the counterclockwise adjacent protomer. |
| **L565M**<br>(gp41<br>HR1<sub>N</sub>) | In Cluster 1-4 Envs, Leu 565 contacts the counterclockwise adjacent gp41 subunit. |
| **Q567K**<br>(gp41<br>HR1<sub>N</sub>) | In most Cluster 1-4 Envs, Lys 567 bonds with gp120 Ser 110 and/or Glu 106 on the counterclockwise adjacent protomer. |
| **K574R**<br>(gp41<br>HR1<sub>C</sub>) | In all Tri FPPR1/2 and TFAR Envs, Arg 574 forms hydrogen bonds with Gln 103 and Asp 107 on the cognate gp120 subunit. |
| **A582T**<br>(gp41<br>HR1<sub>C</sub>) | In all Tri FPPR1/2 and TFAR Envs, Thr 582 can form a hydrogen bond with the main-chain nitrogen of Ala 221 on the cognate gp120 subunit. |
| **b. PTC-destabilizing Env changes** |  |
| **K500R/K502R**<br>(gp120) | In all three chains of the MPER-rich TFAR Env, Lys 502 (near the gp120 C-terminus) forms a cation-π bond with Trp 35 near the N-terminus of the same gp120 subunit. |
| **Q540H**<br>(gp41<br>FPPR) | In all Tri FPPR1/2 and TFAR Envs, Gln 540 contacts residues 41-43 of the cognate gp120 subunit and also forms intrachain bonds that stabilize the FPPR helix. |
| **R542K**<br>(gp41<br>FPPR) | In all Tri FPPR1/2 and TFAR Envs, Arg 542 contacts the adjacent counterclockwise gp41 subunit, bonding with Glu 647 on α9 and Gln 591/Ile 595 on HR1c. |
| **S546D**<br>(gp41<br>HR1<sub>N</sub>) | In Tri FPPR1/2 and all TFAR Envs except t3.F and t1k1.F, Ser 546 interacts with Ala 221 on the cognate gp120 subunit; Asp 546 could form a salt bridge with Arg 542, disrupting the Arg 542-α9 interaction and stabilizing the HR1<sub>N</sub> helix. |
| **G547A**<br>(gp41<br>FPPR) | Ala 547 potentially clashes with Ala 221 on the cognate gp120 in Tri FPPR1/2 and all TFAR Envs except Cluster 3. |
| **Q550A**<br>(gp41<br>HR1<sub>N</sub>) | In all Tri FPPR1/2 and TFAR Envs, Gln 550 contacts the counterclockwise adjacent gp41 (Glu 584 and/or Arg 588) and/or the cognate gp120; in addition, Gln 550 forms strong intrachain hydrogen bonds with backbone atoms (except in t1k1.F and t2k5-2.B). |
| **N553Q/N554Q**<br>(gp41 HR1<sub>N</sub>) | These residues contact cognate/adjacent gp120 subunits and, in some cases, the counterclockwise adjacent gp41 subunit. The asparagine residues are also involved in the formation of intrachain bonds. In t1k1.B TFAR, the adjacent asparagine side chains may bond to each other, supporting a turn. |
| **Q653R**<br>(gp41 α9) | In all three MPER-rich TFAR interfaces, Gln 653 interacts with Arg 503/Val 505 in the gp120 C-terminus. |
| **K655R**<br>(gp41 α9) | Lys 655 contacts the FPPR residue Ser 534 in the counterclockwise adjacent protomer, contributing to the α9-FPPR interaction in the closed interprotomer interface. |
| **L669S**<br>(gp41 MPER) | Leu 669 in MPER<sub>N</sub>.B makes multiple contacts with MPER<sub>C</sub> in chain B (Trp 678, Tyr 681) and in chain D (Thr 676, Leu 679). |
| **N671D**<br>(gp41 MPER) | In MPER<sub>N</sub>.B, Asn 671 makes intrachain contacts with the backbone oxygen atoms of Ala 667 and Ser 668. |
| **W672A**<br>(gp41 MPER) | In MPER.B, Trp 672 interacts with MPER<sub>C</sub> of chain B (Tyr 681) and chain D (Lys 683). |
| **I675V**<br>(gp41 MPER<sub>C</sub>) | In chain B, Ile 675 forms hydrophobic bonds with Trp 670 in MPER<sub>N</sub>.B and Trp 678 in MPER<sub>C</sub>.B. |
|  | **PTC-destabilizing Env changes (continued)** |
| **N677R**<br>(gp41 MPER<sub>C</sub>) | In chain B, Asn 677 interacts with Phe 673.B in the turn between MPER<sub>N</sub> and MPER<sub>C</sub>. In chain D, Asn 677 bonds with Lys 665.B in MPER<sub>N</sub>. |
| **L679A**<br>(gp41 MPER<sub>C</sub>) | Leu 679 in chain B interacts with MPER<sub>C</sub>.F (Asn 671, Asp 674, Ile 675 and Trp 678) and with MPER<sub>C</sub>.B (Ile 682 and Lys 683). |
| **c. Env changes leading to gp120 shedding** |  |
| **Q552A**<br>(gp41<br>HR1N) | In Tri FPPR1/2 and most Cluster 1 TFAR Envs, Gln 552 interacts with the cognate gp120 subunit. |
| **I559A**<br>(gp41<br>HR1N) | In Tri FPPR1/2 and all TFAR Envs except Cluster 4, Ile 559 interacts with either the cognate gp120 or the counterclockwise adjacent gp120. |
| **Q562A**<br>(gp41<br>HR1N) | In all TFAR Envs, Gln 562 forms bonds with the counterclockwise adjacent gp120; in Tri FPPR1/2 Envs, Gln 562 does not interact with gp120 nor does it participate in intrachain bonds that could explain the gp120 shedding phenotype. |
| **T569A**<br>(gp41<br>HR1N) | In most TFAR Envs and Tri FPPR2 Env, Thr 569 interacts with the cognate gp120 subunit. In multiple Envs (including Tri FPPR1 and MPER-rich.F TFAR), Thr 569 og1 forms an intrachain bond with the backbone nitrogen of Gly 572 in HR1c that could strengthen gp120 association. |
| **V570A**<br>(gp41<br>HR1c) | In Tri FPPR1/2 and all TFAR Envs except t2k5.F, Val 570 interacts with the cognate gp120 subunit. |
| **W571A**<br>(gp41<br>HR1c) | In Tri FPPR1/2 and all TFAR Envs, Trp 571 interacts with the cognate gp120 subunit. |

<sup>a</sup> The phenotypes in this table were either previously reported<sup>19,47-49</sup> or were determined for this study.

